# Reduction of Resistance Propensity in a Novel Endochin-like Quinolone

**DOI:** 10.64898/2026.12.15.773005

**Authors:** Katherine M. Liebman, Sovitj Pou, Rolf Winter, Aaron Nilsen, Yuexin Li, Terry M. Riscoe, Binod Nepal, Joanne Morrisey, Mason Handford, Lev N. Zakharov, Rozalia Ana Dodean, Max J. Gramelspacher, Jemma Montgomery, P. Holland Alday, Isaiah N. Lyche, Connor Johnson, Michael W. Mather, Jane X. Kelly, Sandhya Kortagere, Akhil B. Vaidya, Joseph Stone Doggett, Michael K. Riscoe

## Abstract

Effective antimalarial chemotherapy remains critical for treatment and prophylaxis, with a continuing need for new therapies not yet subject to drug resistance. Endochin-Like Quinolones (ELQs) are a group of antiplasmodial compounds that target the plasmodial cytochrome *bc*_1_ complex, similarly to the currently used antimalarial atovaquone. Depending on the substitution pattern of their quinolone core, ELQs target two different sites on cytochrome *bc*_1_, with many ELQs targeting a different site than atovaquone. Here, we describe a series of ELQs that are equally potent *in vitro* both against an atovaquone-resistant strain of *Plasmodium* and a lab-derived ELQ-300-resistant strain developed in response to *in vitro* drug pressure during mechanistic studies of ELQ-300. The lead compound from this new series, ELQ-685, is metabolically stable, is without observed toxicity in animal studies even at relatively high doses (40 mg/kg), and cures mice of malaria (*Plasmodium yoelii*) at 2.5 mg/kg after four daily doses. We here present data on the *in vitro* and *in vivo* activity, *in vitro* toxicity, metabolic stability, and pharmacokinetics of ELQ-685, as well as preliminary mechanistic studies including attempted resistance generation, synergy studies, yDHODH resistance reversal by proguanil, and *in silico* docking to model the *P. falciparum* cytochrome *bc*_1_. We believe that ELQ-685 or a derivative could be a valuable back-up to ELQ-300, should drug resistance arise in the field.

## Introduction

Malaria remains one of the most widespread and deadly of parasitic diseases, accounting for over 200 million clinical cases and more than 500,000 deaths each year.^1,2^ The most lethal form of malaria is caused by *Plasmodium falciparum.* Treatment failures due to antimalarial drug resistance have been reported for all clinically used drugs.^3,4,5^

To address the urgent need for new antimalarial agents we began investigating the quinolone class, guided by the historical drug endochin.^6^ Endochin-like quinolones (ELQs) are a group of antimalarial drug candidates that target the parasite’s cytochrome *bc*_1_ complex (Cyt*bc*_1_), similarly to the clinically used drug, atovaquone.^7,8^ Atovaquone targets the hydroquinone oxidation (Q_o_) site on Cyt*bc*_1_, while ELQs are capable of targeting either the Q_o_ site or the quinone reduction (Q_i_) site. Whether ELQs bind the Q_o_ or Q_i_ site or both appears to be strongly impacted by the substitution pattern of the quinolone ring system.^9,10^ ELQ-300 (Figure 1) emerged from this investigation as a clinical candidate and is currently in Phase I clinical development by the Medicines for Malaria Venture for potential use as a long-acting injectable prophylactic (as MMV055).^11^

**Figure 1:**
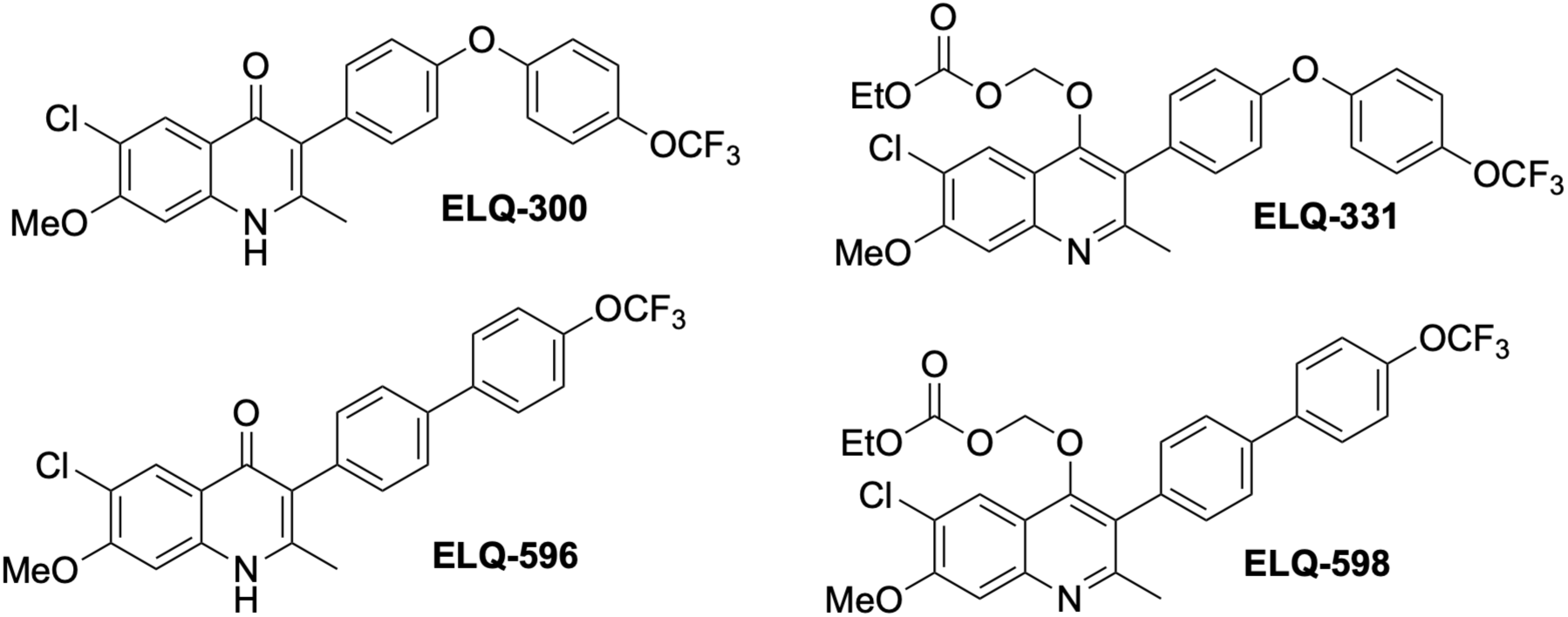
ELQ-300, ELQ-596, and their carbonate ester prodrugs used to improve bioavailability

We recently reported a series of ELQs^12^ where the side chain moiety is changed from a diaryl ether (as in ELQ-300) to a biphenyl (as in ELQ-596, **Figure 1**).

The biphenyl ELQ-596 has enhanced *in vitro* potency, increased *in vivo* efficacy, and improved bloodstream pharmacokinetics compared to its diaryl ether progenitor ELQ-300. The resistance profile of ELQ-596 against *P. falciparum* strains with genetic mutations in Cyt*bc*_1_ demonstrated that, like its predecessor, ELQ-596 likely targets the Q_i_ site of the *P. falciparum* Cyt*bc*_1_ complex. Given the prior work on ELQ-300^7^ and assuming a common mode of action, ELQ-596 is thought to kill *Plasmodium* parasites by blocking the Q-cycle, thereby depleting the pool of ubiquinone required for *de novo* pyrimidine biosynthesis.^13,14^

ELQ-685 (compound **2**) is a structural analog of ELQ-596 that does not exhibit reduced potency against *P. falciparum* parasites having either the Q_o_ site mutation Y268S (the Tm90-C2B strain, resistant to atovaquone) or the Q_i_ site mutation I22L (the D1 strain, resistant to ELQ-300 and ELQ-596). Compound **2** (ELQ-685) lacks the 6-position chlorine atom of ELQ-300 and ELQ-596, and is the biphenyl analog of the previously described ELQ-298 (Figure 2).^7,10^ ELQ-298 was determined to have reduced metabolic stability compared to other ELQ drug candidates (such as ELQ-300) but was also fully potent *in vitro* against *P. falciparum* strains with mutations in either the Q_i_ (strain D1) or Q_o_ (strain Tm90-C2B) coding regions of the cytochrome *b* gene. Here, we present our investigation of compound **2** (ELQ-685) including studies of potency and cross-resistance, antimalarial efficacy in mice, bloodstream pharmacokinetics in rats, and preliminary mechanistic studies.

**Figure 2:**
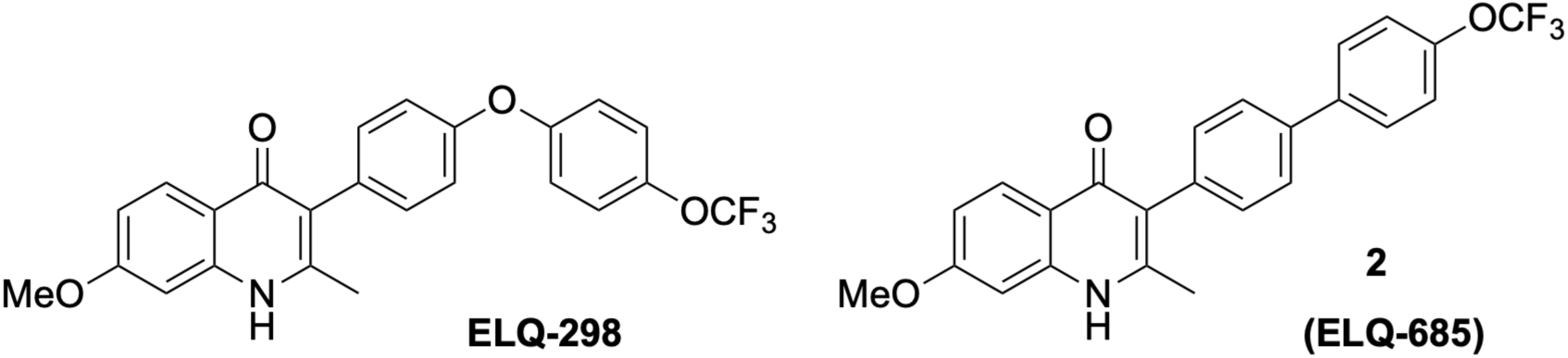
ELQ-298 and compound **2** (ELQ-685)

## Results and Discussion

### Chemistry

Compound **2** (ELQ-685) was made by a permutation of a method recently published by us.^15,12^ The β-keto ester ethyl 3-oxo-2-(4’-(trifluoromethoxy)-[1,1’-biphenyl]-4-yl)butanoate was allowed to react with *meta*-anisidine in the presence of catalytic *para-*toluenesulfonic acid monohydrate (*p*TSA·H_2_O), using a Dean and Stark trap to remove water continuously, to form the Schiff base **1**. Compound **1** was then cyclized in boiling Dowtherm A to form **2 (Figure 3)** via the Conrad-Limpach reaction.^16,17,18,19^

**Figure 3:**
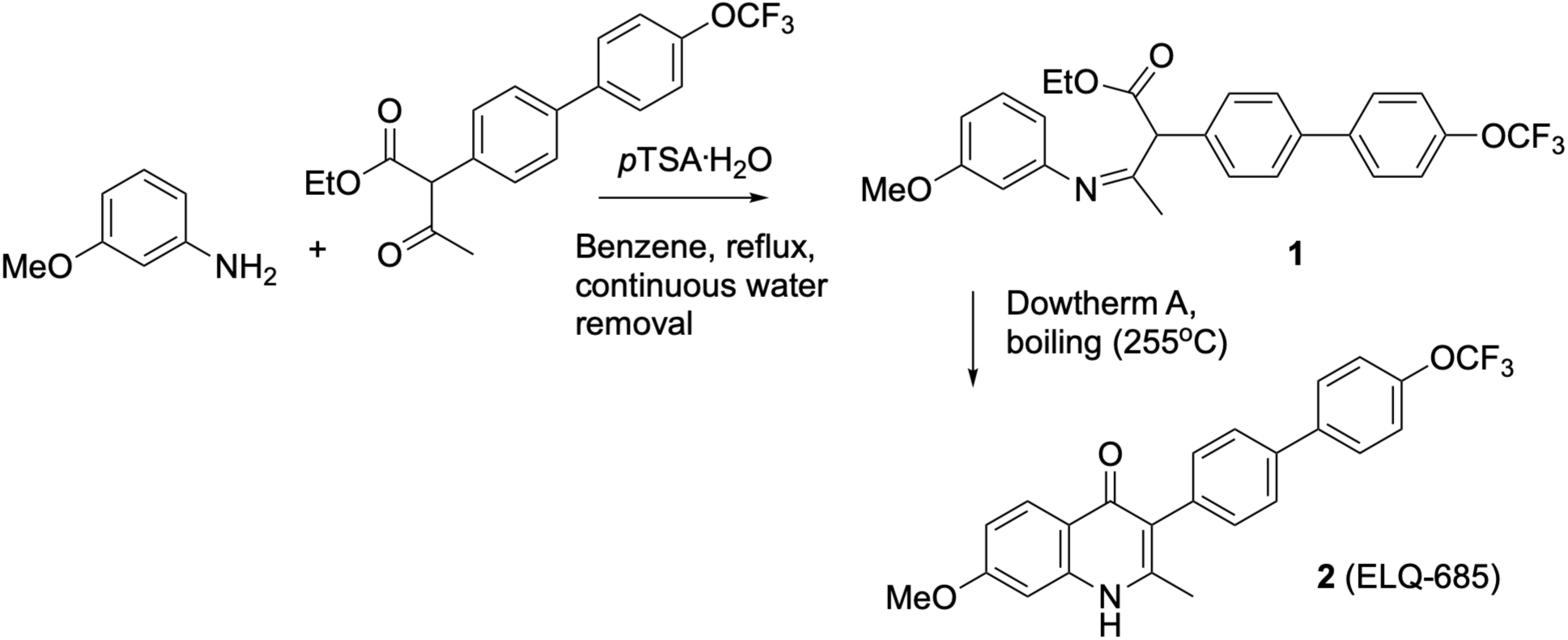
Synthesis of **2** (ELQ-685).

In this Conrad-Limpach cyclization, the formation of two regioisomers is possible (either the desired 7-methoxyquinolone or the undesired 5-methoxyquinolone). Under our conditions, primarily the desired 7-methoxyquinolone was obtained together with a small amount of what we believe to be a 5-hydroxyquinolone, apparently from de-methylation of the 5-methoxy regioisomer of **2** under the high temperature Conrad-Limpach conditions (an observation that has previously been made for related compounds by other workers^20^). This impurity was not isolated but was observed in the ^1^H-NMR spectrum of the crude product, in which it was estimated from the NMR spectrum to be present at 2-14% by mole (averaging 7% by mole during 12 reaction runs). Neither the 5-methoxy regioisomer nor any 7-hydroxyquinolone was observed in the crude product (**Figure 4**).

**Figure 4:**
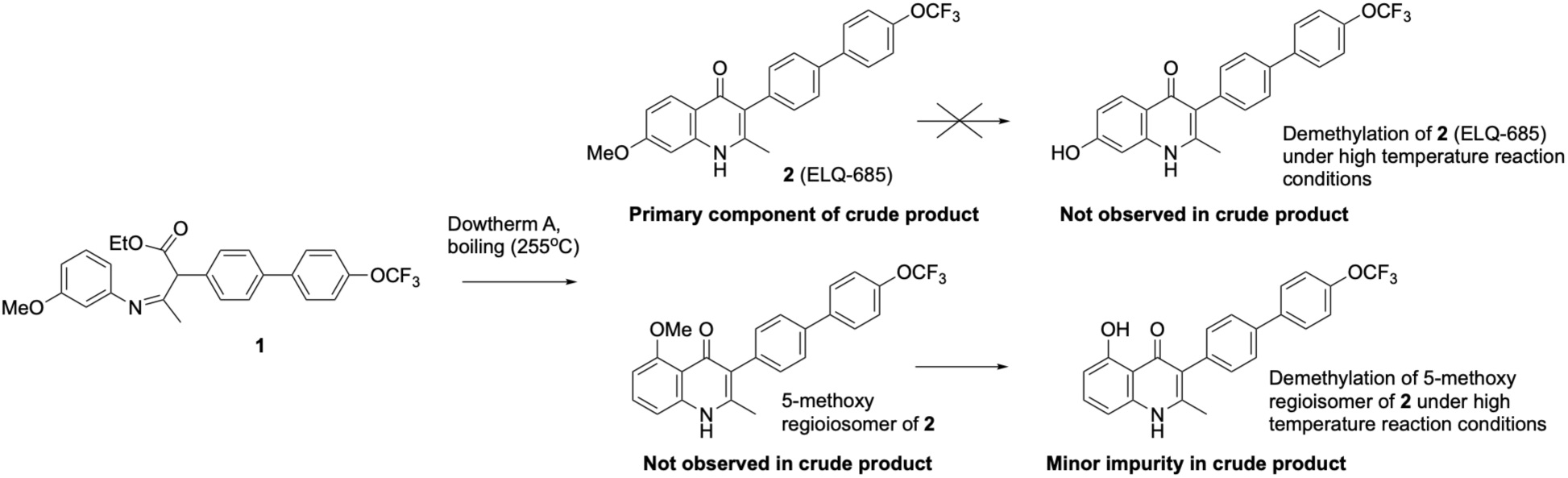
Product mixture from Conrad-Limpach cyclization of **1**.

Crude **2** from Conrad-Limpach cyclization was readily purified by recrystallization from *N,N*-dimethylformamide (DMF). For X-ray crystallography, it was not possible to form sufficiently large crystals by the relatively rapid crystallization method used to purify the bulk reaction product, but by using a slow evaporation method suitably large crystals were obtained. Interestingly, these proved to be a DMF cocrystal (with DMF observable in the resulting X-ray structure as well as by NMR; see X-ray data below).

For *in vivo* testing, prodrug **3** (ELQ-695) was synthesized by reaction with chloromethyl ethyl carbonate by a previously published method (**Figure 5**).^12, 21^

**Figure 5:**
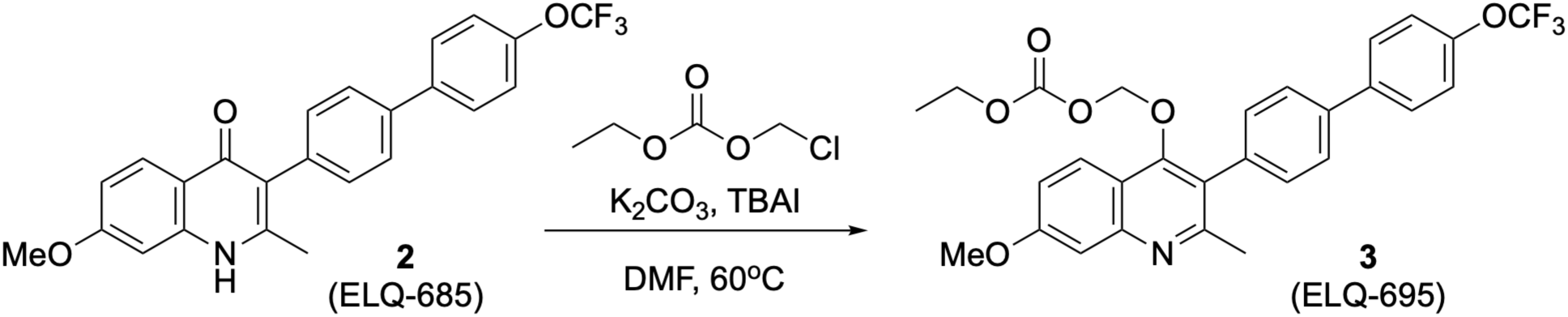
Synthesis of ELQ-695 by reaction with chloromethyl ethyl carbonate in the presence of tetrabutylammonium iodide (TBAI) and potassium carbonate in *N,N*-dimethylformamide (DMF).

### In vitro antiplasmodial activity

Compound **2** (ELQ-685) was initially tested *in vitro* against four laboratory strains of *P. falciparum*: D6, a pan-drug-sensitive strain, Dd2, a strain resistant to multiple currently used antimalarials (including chloroquine, mefloquine, and sulfadoxine-pyrimethamine),^22,23^ D1, a strain that arose in response to pressure by ELQ-300 and possesses an I22L mutation in its cytochrome *b* gene in the region coding for the Q_i_ site that confers resistance to ELQ-300 and ELQ-596 (**Figure 1**),^10^ and Tm90-C2B, a strain with a Y268S mutation in the Q_o_ site that confers resistance to atovaquone.^24,25,26,27^ We found IC_50_s of 8.7 nM, 12 nM, 12 nM, and 6.1 nM for compound **2** (ELQ-685) against D6, Dd2, D1, and Tm90-C2B, respectively (**Table 1**). The similar potency of **2** (ELQ-685) against both D1 and Tm90-C2B suggested that this compound might be capable of targeting both the Q_i_ and the Q_o_ sites of Cyt*bc*_1_ (or might have additional target(s) in the parasite). However, the I22L mutation of D1 specifically arose in response to pressure by ELQ-300, which has a chlorine in position 6 of the 4(1H)-quinolone ring system. Modeling of the enzyme active site shows that this change from isoleucine to leucine likely results in steric hindrance with the chlorine atom of ELQ-300, causing weaker binding and lower *in vitro* efficacy.^10,28^ Both compound **2** (ELQ-685) and ELQ-298 may be capable of circumventing this resistance due to the lack of a bulky atom in position 6, rather than by targeting the Q_o_ site of Cyt*bc*_1_. This is also suggested by the observation that when the 6-chloro substitution of ELQ-300 and ELQ-596 is changed to the smaller fluorine atom in ELQ-316 and ELQ-650, cross resistance in D1 is still seen, but is greatly diminished (**Table 1**).^10^ This hypothesis is further supported by results in *Toxoplasma gondii*, whose active site contains a leucine residue in position 26 (26L, which in *T. gondii* is located in a position analogous to the I22L mutation of *P. falciparum* D1). *T. gondii* is less susceptible to ELQ compounds that have a 6-chloro quinolone ring substitution (IC_50_ = 25 nM for ELQ-300 compared with 0.35 nM for ELQ-316, and 0.08 nM for ELQ-298).^9,29^ When a mutant strain of *T. gondii* was generated by chemical mutagenesis followed by selection with ELQ-316, it was found to have the amino acid substitution T222P in the Cyt*bc*_1_ Q_i_ site.^29^ This strain had >300-fold resistance to the 7-methoxy ELQ-298, suggesting that in *T. gondii* the target of ELQ-298 is indeed the Q_i_ site.^9^ However, the site specificity of ELQ-298 in *P. falciparum* is not known.

**Table 1:** *In vitro* IC_50_ and 95% confidence intervals for compound 2 (ELQ-685) in *P. falciparum* compared with previously published ELQs^12, a^.

| Code | Structure | IC<sub>50</sub>, *Plasmodium falciparum* (nM) |  |  |  |
|  |  | D6 | Dd2 | D1 | C2B |
|---|---|---|---|---|---|
| ATV |  | 0.08<br>(0.07 – 0.09) | 0.4<br>(0.3 – 0.4) | 0.4<br>(0.3 – 0.5) | >1000 |
| ELQ-298 |  | 4.3<br>(3.9 – 4.8) | 13<br>(11 – 16) | 6.1<br>(5.7 – 6.4) | 16<br>(12 – 24) |
| ELQ-300 |  | 3.3<br>(3.0 – 3.5) | 4.2<br>(3.6 – 4.9) | 170<br>(160-190) | 2.5<br>(2.2 – 2.8) |
| ELQ-316 |  | 14<br>(12 – 17) | 21<br>(17 – 28) | 33<br>(28 – 40) | 17<br>(14 – 20) |
| ELQ-400 |  | 0.19<br>(0.15 – 0.23) | 0.44<br>(0.38 – 0.51) | 0.73<br>(0.66 – 0.81) | 19<br>(15 – 26) |
| ELQ-596 |  | 1.4<br>(1.3 – 1.5) | 1.6<br>(1.5 – 1.8) | 450<br>(350 – 660) | 0.69<br>(0.61 – 0.77) |
| ELQ-650 |  | 0.8<br>(0.7 – 0.8) | 1.1<br>(1.0 – 1.3) | 14<br>(12 – 16) | 0.41<br>(0.36 – 0.47) |
| **2**<br>(ELQ-685) |  | 8.7<br>(7.2 – 11) | 12<br>(9.4 – 15) | 12<br>(8.5 – 18) | 6.1<br>(5.0 – 7.5) |

<sup>*a*</sup>IC<sub>50</sub> values represent the concentration of drug that suppresses parasite growth by 50% relative to controls without addition of drug. Compounds were assayed in quadruplicate, and the results were averaged during analysis to give a final IC<sub>50</sub> value together with 95% confidence intervals.

### Assessing compound **2** (ELQ-685) for resistance development

We carried out two independent experiments to assess the ability of *P. falciparum* to develop resistance to compound **2** (ELQ-685). For this purpose, we used a Dd2 line with a high propensity for mutant generation due to an engineered mutation of the parasite DNA polymerase δ that impaired its 3’-5’ proof-reading function.^30^ This parasite line has been shown to have a 5-8-fold higher rate of mutation compared to its parental line, thus providing a more sensitive means to assess the propensity of a compound for resistance development. The 10^9^ mutator Dd2 parasites in a single large flask were subjected to continuous pressure of 10xIC_50_ (200 nM) **2** (ELQ-685) in two independent experiments. Emergence of resistant parasites was monitored over 8 weeks by Giemsa staining. No resistant parasites were detected. We conclude that the minimum inoculation for resistance (MIR) development for **2** (ELQ-685) is >2 x 10^9^. In our hands, this method has been successful in obtaining parasites resistant to other cytochrome *bc*_1_ inhibitors, including atovaquone and endochin. The lack of resistant parasites successfully isolated for **2** (ELQ-685) may therefore indicate that it is quite difficult for the parasite to evolve resistance to **2** (ELQ-685). In contrast to ELQ-300 and ELQ-596, where the I22L mutation of *P. falciparum* D1 likely confers resistance by steric hindrance with the chlorine atom in position 6, there may be a substantial fitness cost for the parasite to evolve a mutation that confers resistance specifically to the 7-methoxy position (or to another part of the ELQ structure). An alternative possible explanation for the difficulty in isolating resistant parasites could be that **2** (ELQ-685) is capable of binding to both the Q_o_ and Q_i_ sites of the parasite Cyt*bc*_1_ complex, and that evolution of resistance might require mutations within both active sites.

### Reversal of yDHODH resistance to compound **2** (ELQ-685) by proguanil

The inability to generate parasites resistant to compound **2** (ELQ-685) could potentially be due to the compound having additional targets beyond the Cyt*bc*_1_ complex. To assess this possibility, we carried out growth-inhibition assays using a parasite line expressing dihydroorotate dehydrogenase from the yeast *Saccharomyces cerevisiae* (yDHOD). We have previously shown that blood stages of *P. falciparum* expressing yDHODH are resistant to all Cyt*bc*_1_ complex inhibitors, and that this resistance is reversed by addition of proguanil.^14^ We have proposed that the resistance of yDHOD transgenic parasites to Cyt*bc*_1_ inhibitors is due to the metabolic bypass for pyrimidine biosynthesis independent of mitochondrial electron transport chain (mtETC), while the reversal of resistance by proguanil results from the inhibition of the secondary generator of mitochondrial membrane potential that becomes essential with inhibition of the mtETC. Therefore, proguanil-mediated reversal of resistance to **2** (ELQ-685) in yDHOD-transgenic parasites would not be seen if the compound were acting through additional target(s) rather than only the Cyt*bc*_1_ complex. As shown in **Figure 6**, *P. falciparum* strain D10 expressing yDHOD (unlike its parental D10 strain) was resistant to **2** (ELQ-685), and this resistance was reversed by the addition of proguanil. These results strongly suggest that **2** (ELQ-685) works only through inhibition of the parasite Cyt*bc*_1_ complex without having an additional target.

**Figure 6:**
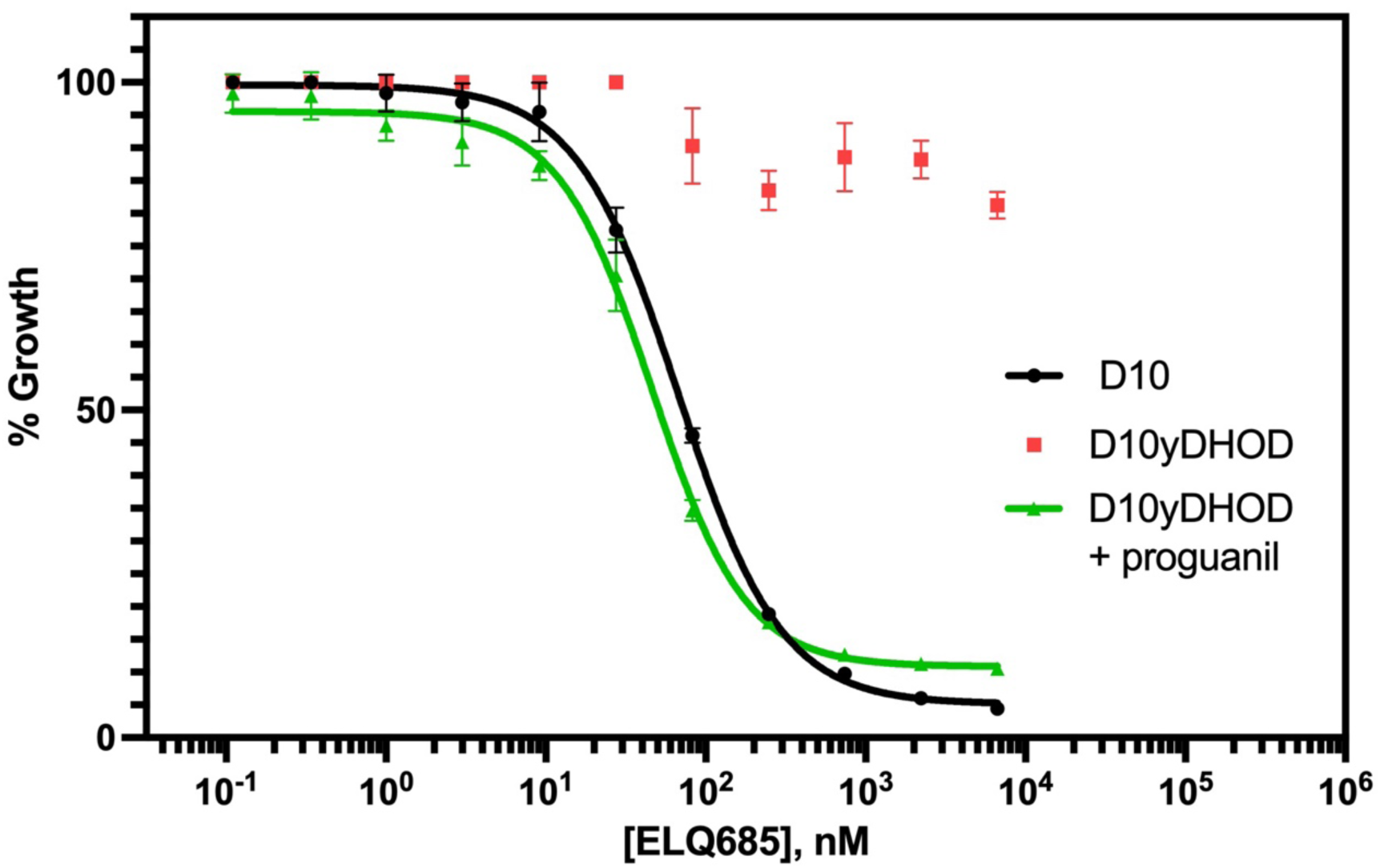
Activity of compound **2** (ELQ-685) against *P. falciparum* strains D10 (drug sensitive) and D10yDHOD (expressing yeast dehydrogenase), and activity of **2** (ELQ-685) against D10yDHOD in the presence of 1 µM proguanil.

### In silico docking study

To gain further insight into the potential binding of compound **2** (ELQ-685) to Cyt*bc*_1_ and its possible site specificity, we performed an *in silico* docking study. The three-dimensional structure of *Plasmodium falciparum* Cyt*bc*_1_ complex containing the cytochrome *b* and Rieske protein subunits was modeled using the crystal structure of *Toxoplasma gondii* cytochrome *bc*_1_ (PDB ID: 9I4X) as a template.^28^ This structure was generated by cryo-electron microscopy (cryo-EM) using *T. gondii* Cyt*bc*_1_ bound to ELQ-300. In the current study, homology modeling was performed using the Molecular Operating Environment (MOE) software.^31^ The modeled structure was subsequently energy-minimized, and appropriate protonation states for ionizable residues were assigned at physiological pH (7.0). Protein–ligand docking was performed using the genetic algorithm-based approach implemented in GOLD (Cambridge Crystallographic Data Centre).^32^ Docking calculations were carried out at both the Q_o_ and Q_i_ binding sites. For each site, 30 ligand conformations were generated to adequately sample the conformational space. The resulting protein–ligand complexes were evaluated using the default GOLD scoring function. Prior to docking, all ligands were energy-minimized using the AMBER ff10 force field implemented in MOE.^33^

Docking results revealed that compound **2** (ELQ-685) may have a significant binding affinity for both the Q_o_ site and the Q_i_ site, with docking scores of 91 and 78, respectively. At the Q_o_ site, the carbonyl oxygen atom of the quinolone moiety forms a hydrogen bond with His320 from the Rieske protein subunit, contributing to the stability of the complex. Additionally, Tyr268 (Rieske subunit), Ile258, and Pro260 interact with the aromatic π-electrons of the quinolone head group, further stabilizing the binding pose. The side chains of Cys319 and Cys304 from the Rieske subunit also engage in significant interactions with the quinolone, enhancing the overall binding strength. The biphenyl tail of ELQ-685 is stabilized through van der Waals interactions with several hydrophobic residues, including Phe123, Phe264, Ile141, Leu144, Val140, and Leu271. At the Q_i_ site, the quinolone portion of ELQ-685 is stabilized by hydrogen bonds formed between the amine (–NH) group and Asp218, and between the carbonyl (>C=O) group and His192. Additional stabilization arises from π–π interactions with aromatic residues Phe210 and Phe30. The biphenyl tail is further stabilized through hydrophobic interactions involving Ile188, Phe185, Leu13, and Leu8 (**Figure 7**).

**Figure 7:**
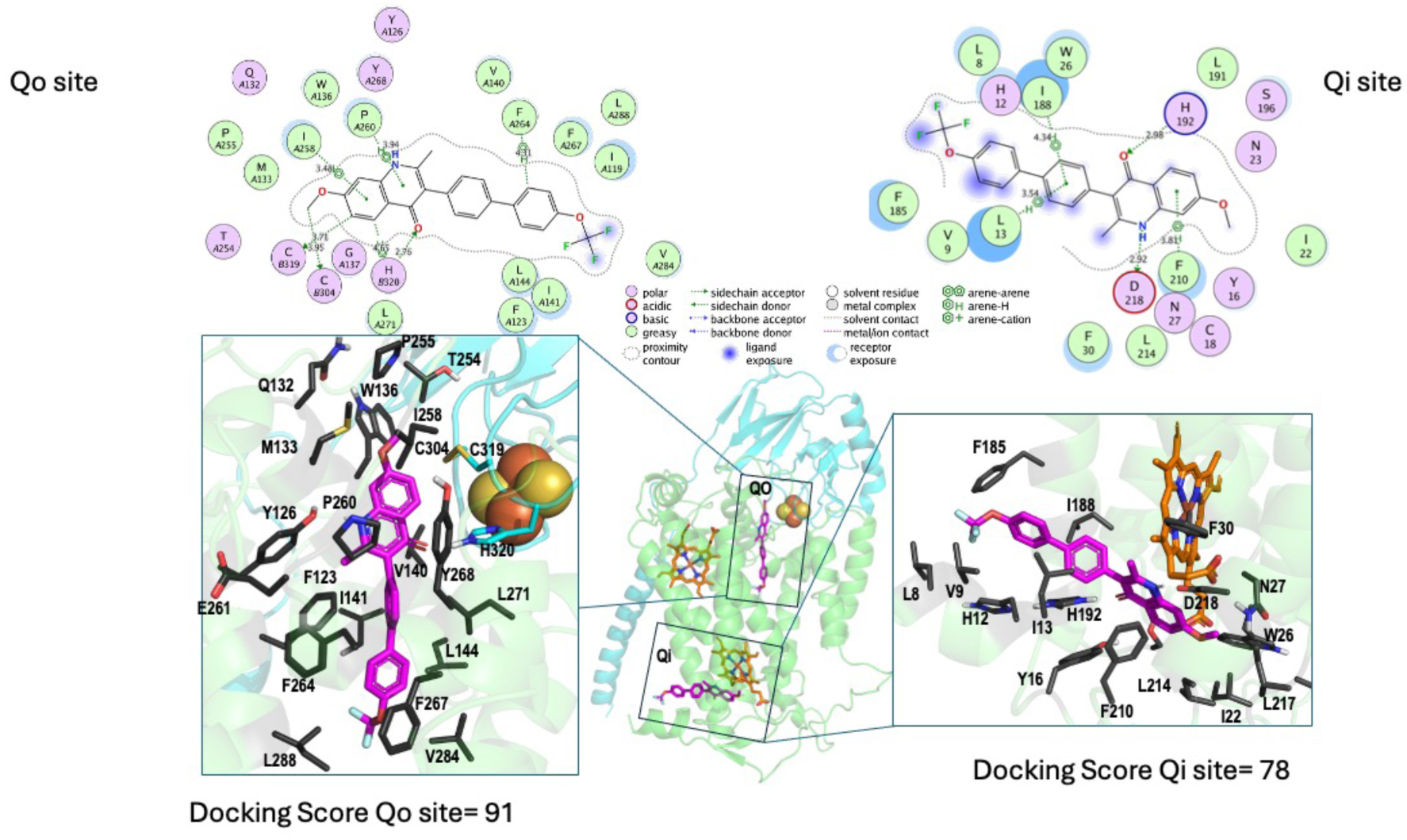
Molecular docking analysis of ELQ-685 at the Q_o_ and Q_i_ binding sites of the *P. falciparum* Cyt*bc*_1_ complex. (Top) Two-dimensional ligand interaction diagrams illustrating the key residue contacts within the Q_o_ site (left) and Q_i_ site (right), with interaction types denoted by the legend. For the Q_o_ site, amino acids from Cyt*bc*_1_ are denoted as A, and those from the Rieske protein are denoted as B. (Center) Three-dimensional model of the Cyt*bc*_1_ complex showing occupation by ELQ-685 of both the Q_o_ and Q_i_ binding pockets. The protein is represented as ribbons and colored green. ELQ-685 is depicted as magenta sticks. Key residue side chains are depicted as sticks and colored by atom type (H, white; O, red; N, blue; C, black). (Bottom left and right) Close-up views of key residues interacting within 5Å of ELQ-685 in the Q_o_ and Q_i_ sites, respectively.

As stated above, the Cyt*bc*_1_ structure used here as a basis for modeling of the three-dimensional structure of *P. falciparum* Cyt*bc*_1_ was that of *T. gondii* bound to ELQ-300 as visualized by cryo-EM.^28^ In that study, ELQ-300 was observed binding to both the Q_o_ and Q_i_ sites of *T. gondii* Cyt*bc*_1_. Here, we modeled docking of ELQ-300 and ELQ-596 to *P. falciparum* Cyt*bc*_1_, and found that both compounds are predicted to interact with both sites. For ELQ-300, the docking scores for the Q_o_ and Q_i_ sites were 77 and 91, respectively, while for ELQ-596 the respective docking scores were 80 and 84 for the Q_o_ and Q_i_ sites (see **Supporting Information**, **Figure S1** and **Figure S2**). While ELQ-685 is predicted by the model to have a relatively stronger affinity for the Q_o_ site compared to ELQ-300 and ELQ-596 (91 vs 78 and 80), the modeling data presented here support a hypothesis that all ELQ compounds, including not only ELQ-400^10,34^ and **2** (ELQ-685) but also ELQ-300 and ELQ-596, may interact with both the Q_o_ and Q_i_ sites of the *P. falciparum* Cyt*bc*_1_. This is consistent with previous observations of activity patterns for ELQs against the wild type strain Dd2 compared to the resistant strains C2B (mutation in the Q_o_ site) and D1 (mutation in the Q_i_ site). Atovaquone is >7800 times less potent against C2B compared with Dd2,^10^ implying that it may have minimal ability to act by any other mechanism than by binding to the Q_o_ site. Compared with atovaquone, ELQ compounds to which C2B exhibits some cross resistance are still relatively active (e.g. for ELQ-400, IC_50_s against Dd2 and the Q_o_ site mutant C2B are 0.44 nM and 19 nM, respectively, thus potency is only 43 times less against C2B than Dd2). It is possible that the reason why ELQ-400 is capable of killing parasites in the range of its C2B IC_50_ (19 nM) is because the C2B mutation does not completely prevent ELQ-400 from entering the Q_o_ site – and that ELQ-400 interacts sufficiently with the Q_o_ site to be lethal. However, it is also possible that ELQ-400 is killing parasites by interacting with both active sites (as has been suggested previously^10,34^). Regarding ELQ compounds that are characterized as Q_i_ targeting^7,8,12^, it is notable that the putative Q_i_ site inhibitors ELQ-300 and ELQ-596 maintain appreciable activity against the Q_i_ site mutant D1, which arose in response to pressure by ELQ-300 (for ELQ-300, IC_50_ = 170 nM, 40 times less potent and for ELQ-596, IC_50_ = 450 nM, 280 times less potent; **Table 2**). These observations may be explained by the hypothesis that ELQ compounds such as ELQ-300, ELQ-596, and **2** (ELQ-685) interact exclusively with a single site (e.g., the Q_i_ site), but that the resistance mutation of D1 weakens the binding of ELQ-300 and ELQ-596 to the active site without fully preventing inhibition. This notion is supported by the *T. gondii* ELQ-300-bound Cyt*bc*_1_ cryo-EM structure^28^, in which ELQ-300 is shown bound to the Q_i_ site even though wild type *T. gondii* naturally has leucine at position 26, analogous to the I22L mutation in *P. falciparum* strain D1. However, based on the modeling data presented here, there appears to be nothing about the wild type *P. falciparum* Cyt*bc*_1_ structure that inherently prevents ELQ-300 (or ELQ-596) from interacting with either site (as observed by cryo-EM in *T. gondii*, where ELQ-300 was observed binding to both active sites^28^). Our model predicts that both ELQ-300 and ELQ-596 as well as compound **2** (ELQ-685) may be capable of binding both sites, and it is possible that interaction with the Q_o_ site is the reason for the activity of ELQ-300 and ELQ-596 against the D1 strain. It should be noted that the two hypotheses presented here are not mutually exclusive: the D1 mutation may weaken binding of ELQ-300 and ELQ-596 to the Q_i_ site, and at the same time ELQ-300 and ELQ-596 may also interact with the Q_o_ site to some extent. Thus, the observed IC_50_s may result from a combination of the propensity of ELQ-300 and ELQ-596 to overcome D1 resistance and to act by binding to the Q_o_ site. Meanwhile, because of the prediction of a relatively strong interaction with the Q_o_ site for all three compounds (ELQ-300, ELQ-596, and **2** (ELQ-685)), it cannot be concluded from our modeling that the dramatically improved IC_50_ of **2** against the Q_i_-site mutant D1 is due to the improved ability of **2** to target the Q_o_ site. The relevance of the predicted dual site binding to the *in vivo* biological activity of the three drugs is not clear and requires further investigation.

**Table 2:** IC_50_ ratios against resistant *P. falciparum* strains D1 and C2B compared with Dd2 for representative ELQ compounds.

| Compound | IC<sub>50</sub>, Dd2 (nM) | IC<sub>50</sub>, D1 (nM) | IC<sub>50</sub>, C2B (nM) | IC<sub>50</sub> ratio (D1/Dd2) | IC<sub>50</sub> ratio (C2B/Dd2) |
|---|---|---|---|---|---|
| ELQ-300 | 4.2 | 170 | 2.5 | 40 | 0.60 |
| ELQ-400 | 0.44 | 0.73 | 19 | 1.7 | 43 |
| ELQ-596 | 1.6 | 450 | 0.69 | 280 | 0.43 |
| **2** (ELQ-685) | 12 | 12 | 6.1 | 1.0 | 0.51 |

### Isobolar experiments

To further investigate whether compound **2** (ELQ-685) is likely to target primarily either the Q_i_ or the Q_o_ site of Cyt*bc*_1_, or whether it may target both sites, a series of *in vitro* fixed ratio isobolar IC_50_ experiments were performed using *P. falciparum* strains D6 and Dd2.^35,36,37,38^ Drugs were diluted in fixed ratios (4:1, 3:2, 2:3, and 1:4) using starting concentrations to allow for well-defined dose-response curves for each combination and for the intrinsic value for the two drugs alone. In each case, 50% inhibitory concentration (IC_50_) data were determined, and fractional inhibitory concentrations (FICs) were then calculated using the following equations: FIC (A) = IC_50_ of drug A in combination/IC_50_ of drug A alone; FIC (B) = IC_50_ of drug B in combination/IC_50_ of drug B alone; FIC index = FIC (A) + FIC (B). Isobolograms were constructed by plotting a pair of FICs for each combination. A straight diagonal line (FIC index = 1) indicates an additive effect of the two drugs, a concave curve (FIC index <1) indicates synergy of the combination, and a convex curve (FIC index >1) indicates antagonism. We tested combinations of **2** (ELQ-685) with atovaquone (targeting the Q_o_ site),^39^ ELQ-300 or ELQ-596 (both of which have been shown to target the Q_i_ site),^7, 8, 12^ and ELQ-400 (believed to target both sites, but apparently having a stronger affinity for the Q_o_ site; **Table 1**).^34,37^ We found that **2** (ELQ-685) interacts in an essentially additive fashion with ELQ-596 (FIC = 0.98^D6^, 0.82^Dd2^) and ELQ-300 (FIC = 0.93^D6^, FIC = 1.1^Dd2^), but is modestly synergistic with ELQ-400 (FIC = 0.62^D6^, 0.57^Dd2^) and atovaquone (FIC = 0.75^D6^, 0.69^Dd2^; **Table 3** and **Supporting Information**, **Figure S3** and **Figure S4**). Overall, the results from these synergy experiments imply that **2** (ELQ-685) targets the Q_i_ site and may not significantly target the Q_o_ site, or perhaps that its potential Q_o_ site binding (predicted by modeling above) may not be relevant to its biological activity.

**Table 3:** Fractional inhibitory concentration (FIC) from fixed-ratio *in vitro* isobolar experiments.

| Drug combination | *P. falciparum* strain | FIC |
|---|---|---|
| **2** (ELQ-685) + atovaquone | D6 | 0.75 |
|  | Dd2 | 0.69 |
| **2** (ELQ-685) + ELQ-300 | D6 | 0.93 |
|  | Dd2 | 1.1 |
| **2** (ELQ-685) + ELQ-596 | D6 | 0.98 |
|  | Dd2 | 0.82 |
| **2** (ELQ-685) + ELQ-400 | D6 | 0.62 |
|  | Dd2 | 0.57 |
| **2** (ELQ-685) + proguanil | D6 | 0.70 |
|  | Dd2 | 0.61 |

We also assessed combinations of **2** (ELQ-685) with proguanil, the clinical partner drug of atovaquone. Proguanil exhibits synergy with atovaquone, and coadministration of the two drugs prevents recrudescence that is observed after atovaquone monotherapy. Proguanil may synergize with atovaquone by decreasing the concentration at which ATV is able to collapse the mitochondrial membrane potential, increasing the time during which ATV remains active in the patient.^40^ In previous studies, synergy with proguanil has also been observed in *P. falciparum* for ELQ compounds,^7, 41,42^ and we here report that proguanil shows modest synergy with ELQ-685 (FIC = 0.70^D6^, 0.61^Dd2^).

### In vitro metabolic stability

Based on historical data for ELQ-298, ELQ-300, and ELQ-596, we expected compound **2** (ELQ-685) to be relatively metabolically unstable in pooled liver microsomes compared to its 6-chloro-7-methoxy analog ELQ-596, similarly to what has been reported for ELQ-298 compared with ELQ-300.^7, 8^ Hence, the metabolic stability of **2** (ELQ-685) was evaluated in liver microsomes from mice, rats, and humans. For each species, pooled liver microsomes were incubated at 37°C with ELQ-685 at a concentration of 0.75 mg/mL. Ketanserin was used as a control compound with relatively low metabolic stability. Samples were taken at intervals over 45 minutes followed by quenching of the reaction and detection of the test compound by LC-MS/MS. Unexpectedly, we observed that **2** (ELQ-685) was extremely stable in microsomes from all three species, with minimal to no breakdown observed during the test period. Based on our data, the predicted T_1/2_ for ELQ-685 is >4000 minutes, and its predicted intrinsic clearance (Cl_int_) is 0 mL/min/kg for mouse and human and 0.605 mL/min/kg for rat (**Table 4**). Because previously published metabolic stability data for ELQ-298 (as hepatic extraction ratio, E_H_) had indicated that this compound was relatively unstable in rat and human liver microsomes (E_H_ = 0.24 and 0.50 in rat and human, respectively, where a compound with E_H_ <0.2 is considered to be relatively stable) compared to its analog ELQ-300 (E_H_ <0.2 in both rat and human), we decided to re-assess the stability of both ELQ-298 and ELQ-300 under the same experimental conditions used here to assess the stability of **2** (ELQ-685). As expected from earlier reported results, ELQ-300 remains quite stable in human and rat liver microsomes (in rat microsomes, T_1/2_ = 7.27 minutes and Cl_int_ = 3.42 mL/min/kg; in human microsomes, T_1/2_ = 39,100 minutes and Cl_int_ = 0.0444 mL/min/kg, giving E_H_ <0.2 for both species). In rat liver microsomes, ELQ-298 was more stable than predicted based on earlier reported results (T_1/2_ = 341 minutes and Cl_int_ = 7.29 mL/min/kg, giving E_H_ <0.2), although significantly less stable than ELQ-685. In human liver microsomes, ELQ-298 was quite stable (T_1/2_ = 2370 minutes and Cl_int_ = 0.732 mL/min/kg in human, giving E_H_ <0.2). In this study, the difference in stability between ELQ-300 and ELQ-298 in human liver microsomes was not significant, in contrast to earlier reported data. This may indicate that ELQ-298 is worth revisiting as a backup candidate for the current Phase I clinical candidate ELQ-300.

**Table 4:** *In vitro* metabolic stability of ELQ compounds in liver microsomes.

| Compound | Mouse liver microsomes |  | Rat liver microsomes |  | Human liver microsomes |  |
|  | T<sub>1/2</sub> (minutes) | Cl<sub>int</sub> (mL/min/kg) | T<sub>1/2</sub> (minutes) | Cl<sub>int</sub> (mL/min/kg) | T<sub>1/2</sub> (minutes) | Cl<sub>int</sub> (mL/min/kg) |
|---|---|---|---|---|---|---|
| ELQ-298 | 667 | 8.19 | 341 | 7.29 | 2370 | 0.732 |
| ELQ-300 | ND | ND | 727 | 3.42 | 39,100 | 0.0444 |
| ELQ-596 | 4760 | 1.15 | Infinite | 0 | Infinite | 0 |
| **2** (ELQ-685) | Infinite | 0 | 4110 | 0.605 | Infinite | 0 |

### In vitro cytotoxocity

To test for toxicity of **2** (ELQ-685) against human cells, confluent monolayers of human foreskin fibroblasts (HFFs) were exposed to serial dilutions of **2** (ELQ-685) and rotenone from 19 nM to 10 µM. Compounds were tested in both glucose medium and glucose-free medium supplemented with galactose. Glucose medium consisted of DMEM with 25 mM glucose, 1 mM sodium pyruvate, 1x GlutaMAX, and 10% Fetal Clone I (Hyclone). Galactose medium consisted of DMEM supplemented with 25 mM galactose, 1 mM sodium pyruvate, 1xGlutaMAX, and 10% Fetal Clone I. Importantly, use of galactose rather than glucose forces the cells to produce ATP through oxidative phosphorylation (effectively reversing the “Crabtree Effect”), which then makes them sensitive to mitochondrial toxicants.^43^ Briefly, HFF cells were allowed to proliferate in each well of a 384 well plate until a confluent monolayer had been reached across the entire plate. At this time the culture medium was removed and replaced with complete medium consisting of DMEM-Glucose or DMEM-Galactose as described above and with or without test agent or positive control. After 72 hours of exposure, ATP levels of the HFF cells were quantified using a CellTiter-Glo kit (Promega) by luminescence. 50% cytotoxic concentrations (CC_50_) were calculated by non-linear regression analysis using Prism software.^44^ As shown in **Table 5**, the CC_50_ was >10 µM for **2** (ELQ-685) in both glucose and galactose media. The CC_50_ of rotenone, a complex 1 inhibitor used as a positive control, was >10 µM in glucose media and <19 nM in galactose media. ATP levels were not significantly different between control HFFs (drug-free condition) cultured for 72 hours in glucose media or galactose media. The data combine to show that **2** (ELQ-685) is not cytotoxic toward a reference human cell line, HFF, under conditions requiring an intact and functioning mitochondrial electron transport chain at concentrations as high as 10 µM.

**Table 5.** Cytotoxicity of 2 (ELQ-685) against human foreskin fibroblast cells (HFF) in both glucose- and galactose-containing medium to address the impact of a “Crabtree Effect”. Rotenone served as the positive control inhibitor.

| **Compound** | **Cytotoxicity, IC<sub>50</sub> value, µM\*** |  |
|  | **+Glucose** | **+Galactose** |
|---|---|---|
| Rotenone | >10 µM | <<19 nM |
| ELQ-685 | >10 µM | >10 µM |

\*Compounds were tested in DMEM medium supplemented with 10% Fetal Clone I serum (Hyclone), 50 Units/mL penicillin (Gibco), 50 µL/mL streptomycin (Gibco), and 1x GlutaMAX (Gibco). Test plates were incubated in a humidified incubator at 37 °C and 5% carbon dioxide for 72 hours before final assessment using the CellTiterGlo test reagent. Assays were performed in quadruplicate with 3 replicates.

### Activity against mammalian cytochrome bc_1_

Among eukaryotic species, portions of the mitochondrial cytochrome *b* gene are highly conserved. To avoid toxicity to the mammalian host, a drug candidate targeting Cyt*bc*_1_ must be specific to the Cyt*bc*_1_ of the target organism and not inhibit mammalian Cyt*bc*_1_. In previous work with ELQ compounds, we have found that some inhibit mammalian Cyt*bc*_1_ while others do not. This seems to be determined to some extent by the substitution of the quinolone ring system, with the 5,7-difluoro ELQ-400 exhibiting a moderate degree of host inhibition while the 7-methoxy ELQ-298 and the 6-chloro,7-methoxy ELQ-300 and ELQ-596 exhibit no detectable inhibition up to 10µM.^7, 8, 12, 37^ We assessed the ability of **2** (ELQ-685) to inhibit mammalian Cyt*bc*_1_ using mitochondria isolated from bovine heart and using absorbance to measure reduction of cytochrome *c*.^12, 45, 46^ At 20 μM **2** (ELQ-685), we found no difference in reduction of cytochrome *c* relative to an untreated control, indicating that **2** (ELQ-685) does not inhibit mammalian Cyt*bc*_1_ even at this relatively high concentration. By contrast, the control compound azoxystrobin exhibited complete reduction of cytochrome *c* even at the lower concentration of 10 μM. We therefore conclude that **2** (ELQ-685) is unlikely to exhibit host toxicity by this mechanism, even at concentrations that are well above those to which a patient would likely to be exposed during treatment.

### In vivo activity of **2** (ELQ-685)

Considering its high *in vitro* metabolic stability, lack of mammalian mitochondrial toxicity, and intriguing *in vitro* activity across *P. falciparum* strains including those resistant to ELQ-300 and atovaquone, we decided to assess the activity of compound **2** (ELQ-685) *in vivo*. In common with other ELQ compounds, the melting point of **2** (389.8 – 392.1°C) indicated that it has high crystallinity, with a higher melting point than ELQ-300 (312-314°C^21^) and even ELQ-596 (348.1 – 351.9°C; **Table 6**). High crystalline lattice strength is expected to lead to low oral bioavailability.^47^ For *in vivo* testing, we therefore adopted a prodrug approach beginning with the same alkoxycarbonate ester promoiety that has been used successfully for clinical candidate ELQ-331 (a prodrug of ELQ-300) as well as back-up candidate ELQ-598 (a prodrug of ELQ-596).^12, 21^ As expected based on observations from the conversion of ELQ-300 and ELQ-596 to their respective prodrugs ELQ-331 and ELQ-598, **2** (ELQ-685) prodrug **3** (ELQ-695) showed a substantial drop in melting point (mp = 111.0-112.0°C) compared to its parent **2** (mp = 389.8-392.1°C (dec.)), indicating reduced crystallinity.

**Table 6:** *In vivo* activity of compound 2 (ELQ-685) and its prodrug 3 (ELQ-695) compared with previously published ELQ compounds^12^.

| Compound | Melting point, <sup>o</sup>C | Blood stage *in vivo* efficacy, mg/kg/day (oral gavage) |  |  |  |
|  |  | 4-day Peters test results |  |  | Single dose cure |
|  |  | ED<sub>50</sub> | ED<sub>90</sub> | NRD |  |
|---|---|---|---|---|---|
| ELQ-300<sup>*</sup> | 310 (dec.) | 0.02 | 0.06 | 1.0 | >25 |
| ELQ-331<sup>‡</sup> | 117 | 0.02 | 0.05 | 1.0 | 3 |
| ELQ-596* | 348.1 – 351.9 (dec.) | 0.01 | 0.021 | 0.3 | ND |
| ELQ-598<sup>‡</sup> | 136 – 138 | 0.005 | 0.0065 | 0.12 | 0.3 |
| **2** (ELQ-685)\* | 389.8-392.1 (dec.) | 0.1 | 0.2 | >3 | ND |
| **3** (ELQ-695)<sup>‡</sup> | 111.0-112.0 | 0.1 | 0.2 | 2.5 | >40 |
| ATV | 217 | 0.1 | ND | 10 | 10 |
| CQ | NT | 1.6 | 2.7 | >64 | >64 |

\*Parent drug without promoiety; <sup>‡</sup> Prodrug. For the prodrugs, dosages in table are given as parent drug equivalents. Dec. = decomposition.

Both the parent drug **2** (ELQ-685) and its prodrug **3** (ELQ-695) were then assessed for activity *in vivo*. Firstly, we set out to determine a non-recrudescence dose (NRD), ED_50_, and ED_90_ using a modified 4-day Peters test.^48^ On Day 0, the test animals were inoculated with *P. yoelii*-infected blood (35,000 infected red cells) from a donor mouse by tail-vein injection. On days 1, 2, 3, and 4, animals were dosed with PEG-400 solutions of **2** (ELQ-685) or **3** (ELQ-695) by oral gavage. On the fifth day, a blood smear was prepared from a drop of blood taken from the tail. The smear was fixed with methanol and stained with Giemsa, and percent parasitemia was determined microscopically. ED_50_ and ED_90_ were determined relative to the percent parasitemia of the control on Day 5 (under this protocol, on Day 5 the percent parasitemia of the control is typically about 20%). For the NRD, determination of percent parasitemia was repeated at intervals of about one week for 30 days. Animals whose blood sample was clear of parasites on day 30 were considered to be cured. From two separate studies, for **2** (ELQ-685), ED_50_ and ED_90_ were 0.1 and 0.2 mg/kg, respectively; for **3** (ELQ-695), ED_50_ and ED_90_ were also 0.1 and 0.2 mg/kg. **2** (ELQ-685) was not capable of delivering a NRD up to 3 mg/kg, close to the solubility limit in PEG-400. For **3** (ELQ-695), the NRD was 2.5 mg/kg, somewhat inferior to the NRD of 1.0 mg/kg obtained for preclinical candidate ELQ-331.^21^

Drug candidates capable of giving a single-dose cure are appealing for reasons of drug cost, acceptability to patients, and especially patient adherence, which has a strong impact on the avoidance of resistance development^49,50^ (although the advisability of a single dose approach recently has been questioned^51^). We therefore wanted to determine whether **3** (ELQ-695) is capable of delivering a single dose cure (SDC). We used the same protocol as described above for NRD determination, except that we used a single dose on Day 1 only. At a dose of 10 mg/kg, no animals were cured. Compound **3** (ELQ-695) cured some animals in each group at 20 mg/kg (1/4), 30 mg/kg (3/4), and 40 mg/kg (3/4), but failed to cure all animals even at 40 mg/kg. At 30 mg/kg and 40 mg/kg, recrudescence occurred on Day 19 for the animals that were not cured. These results differ markedly from results obtained using ELQ-331, the prodrug of clinical candidate ELQ-300 (SDC achieved at 3 mg/kg), despite its similar *in vitro* activity and relatively similar *in vivo* ED_50_, ED_90_, and NRD (**Table 6**).

### In vivo efficacy of **3** (ELQ-695) in mice infected with P. yoelii strains resistant to atovaquone (ATV) and ELQ-300

We have previously reported the isolation of strains of *P. yoelii* that are resistant to atovaquone (*Py^ATV-R^*) and to ELQ-300 (*Py^300-R^*).^38^ Genetic sequencing of these strains has revealed mutations in Cyt*bc*_1_. For *Py^ATV-R^*, this mutation is in the Q_o_ site (Y268C), while for *Py^300-R^* it is in the Q_i_ site (I22L). Because ELQ-685 is equally active *in vitro* against strains of *P. falciparum* that harbor resistance to atovaquone (Tm90-C2B) and ELQ-300 (D1), we wanted to determine whether this activity would carry over to *in vivo* efficacy. We therefore determined ED_50_ and ED_90_ for the **2** (ELQ-685) prodrug **3** (ELQ-695) in mice infected with wild-type *P. yoelii*, *Py^ATV-R^*, or *Py^300-R^* using the same 4-daily dose protocol described above for the determination of ED_50_ and ED_90_. In this experiment the **2** (ELQ-685) prodrug **3** (ELQ-695) appeared to be equally effective against all three strains of *P. yoelii* (**Table 7**).

**Table 7:** *In vivo* activity of prodrug 3 (ELQ-695) against strains of *P. yoelii* resistant to atovaquone and ELQ-300.

| Compound | Blood stage *in vivo* efficacy, mg/kg/day<sup>\*</sup> (oral gavage)<br>4-day Peters test results |  |  |  |  |  |
|  | *P. yoelii,* wild type |  | *P. yoelii,* ELQ-300<sup>R</sup> |  | *P. yoelii,* ATV<sup>R</sup> |  |
|  | ED<sub>50</sub> | ED<sub>90</sub> | ED<sub>50</sub> | ED<sub>90</sub> | ED<sub>50</sub> | ED<sub>90</sub> |
|---|---|---|---|---|---|---|
| **3** (ELQ-695) | 0.2 | 0.2 | 0.1 | 0.2 | 0.08 | 0.2 |

\*Dosages are given as parent drug equivalents.

### Pharmacokinetics of **2** (ELQ-685) and **3** (ELQ-695) in male rats

In an effort to explain the lack of single dose cure efficacy by **2** (ELQ-685) as its prodrug **3** (ELQ-695) even at high doses, we turned to a pharmacokinetic study. The pharmacokinetics (PK) of **2** (ELQ-685) and **3** (ELQ-695) were evaluated in male rats following a single oral dose of **3** (ELQ-695) at 10.0 mg/kg (equivalent to 8.06 mg/kg of ELQ-685) and an intravenous dose of **2** (ELQ-685) at 0.300 mg/kg. After oral administration, plasma concentrations of **3** (ELQ-695) were much lower than those of **2** (ELQ-685) but remained detectable up to 24 h. Plasma concentration-time profiles for both compounds after oral and intravenous dosing are presented in **Figure 8**, with the corresponding PK parameters summarized in **Table 8**.

**Figure 8:**
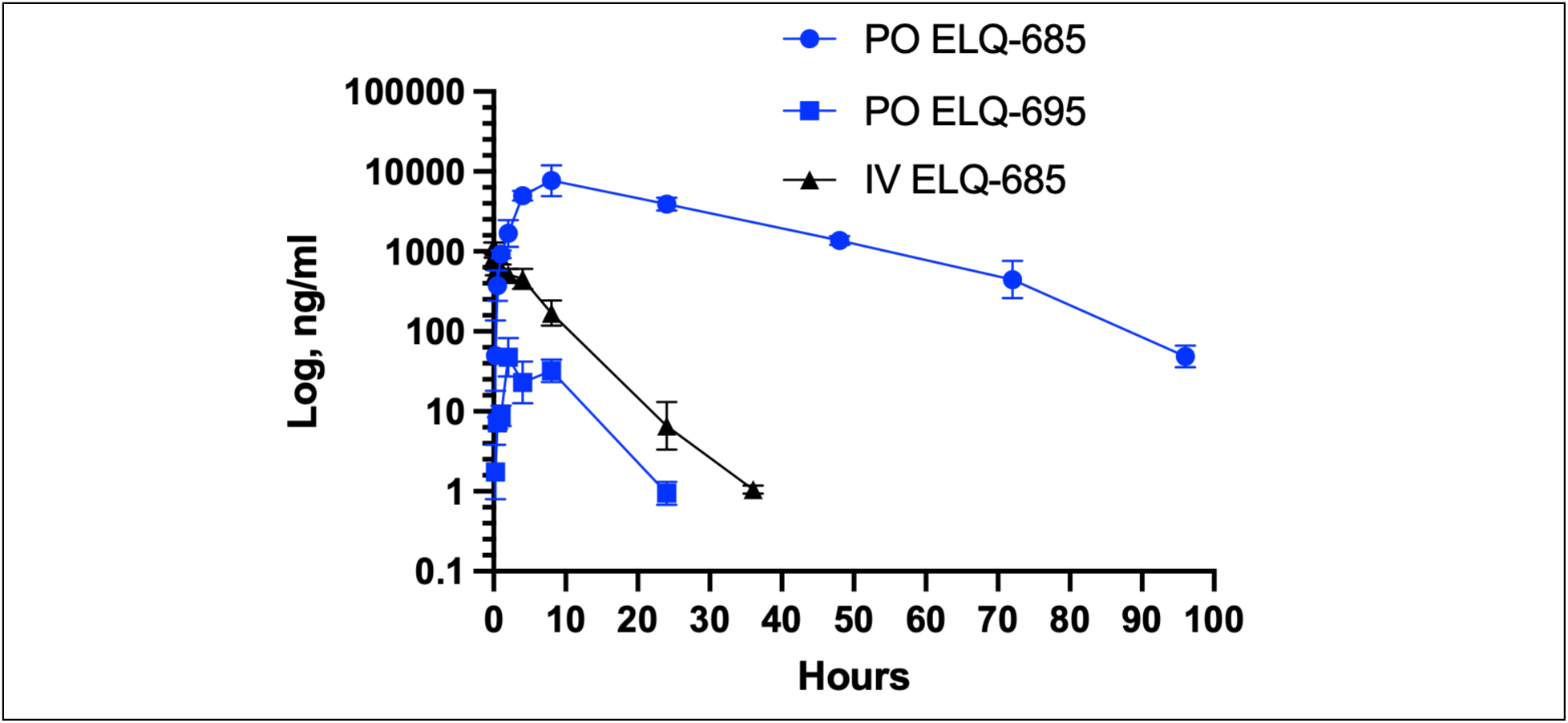
Mean **2** (ELQ-685) and **3** (ELQ-695) plasma concentration-time profile following a single oral dose of **3** (ELQ-695) of 10.0 mg/kg (equivalent to 8.06 mg/kg of **2** (ELQ-685)) and an intravenous dose of **2** (ELQ-685) of 0.300 mg/kg in rats.

**Table 8:** Disposition characteristics of parent drug 2 (ELQ-685) and its prodrug 3 (ELQ-695) following a single oral dose of 3 (ELQ-695) at 10.0 mg/kg (equivalent to 8.06 mg/kg of 2 (ELQ-685)) and an intravenous dose of 2 (ELQ-685) at 0.300 mg/kg. *.

| PK Parameter Estimate | **3 (ELQ-695), PO**<br>(Dose given as **3** (ELQ-695)) | **2 (ELQ-685), PO**<br>(Dose given as **3** (ELQ-695)) | **2 (ELQ-685), IV**<br>(Dose given as **2** (ELQ-685)) |
|---|---|---|---|
| Dose (mg/kg) | 10.0 | 8.06* | 0.300 |
| T<sub>max</sub> (hr) | 4.00 | 6.67 | ND |
| C<sub>max</sub> (ng/mL) | 58.2 | 8310 | ND |
| T<sub>1/2</sub> (hr) | 3.97 | 12.0 | 3.44 |
| AUC<sub>0-inf</sub> (ng*hr/mL) | 492 | 226000 | 5040 |
| Vd<sub>ss</sub> (L/kg) | ND | ND | 0.291 |
| CL (L/hr/kg) | ND | ND | 0.0600 |
| MRT<sub>0-inf</sub>(hr) | 6.41 | 23.5 | 4.88 |
| AUC<sub>ratio</sub> (%) | 0.176 | ND | ND |
| F (%) | ND | 146 | 100 |

<sup>\*</sup>Dose of **2** (ELQ-685) is the apparent dose derived from assuming that all **3** (ELQ-695) was converted to only **2** (ELQ-685). All PO PK parameters for **2** (ELQ-685) are apparent values. The values of the different parameters are the mean value obtained from 3 male rats.

Following oral administration of **3** (ELQ-695), **2** (ELQ-685) reached a maximum plasma concentration (C_max_) of 8310 ng/mL at 6.67 hours (T_max_), while **3** (ELQ-695) achieved a C_max_ of 58.2 ng/mL at 4 h. The elimination half-lives (T₁_/_₂) of **2** (ELQ-685) and **3** (ELQ-695) were 12.0 and 3.97 h, with exposures (AUC₀_–inf_) of 226,000 and 492 ng·h/mL, respectively, giving an AUC₀_–inf_ ratio (**3** (ELQ-695)/**2** (ELQ-685)) of 0.18%.

After intravenous administration of **2** (ELQ-685, 0.3 mg/kg), the compound exhibited a T₁/₂ of 3.44 h, an AUC₀_–inf_ of 5040 ng·h/mL, a clearance (CL) of 0.06 L/h/kg, and a steady-state volume of distribution (Vd_ss_) of 0.291 L/kg. The observed half-life is consistent with the theoretical relationship T₁_/_₂ = (0.693*Vd_ss_)/CL = 3.36 h.^52^ The relatively low CL compared with hepatic blood flow in male rats (5.97 L/h/kg)^53^ suggests that the liver does not extensively metabolize **2** (ELQ-685) and is consistent with the *in vitro* relative stability of **2** (ELQ-685) in rat liver microsomes (T₁_/_₂ = 4110 min). Therefore, based on the formula for the determination of T_1/2_, the observed half-life in rats appears to be primarily driven by the small volume of distribution (Vd_ss_) rather than by hepatic metabolism or other routes of clearance, including excretion via renal, biliary, and other tissue routes.

We believe that the longer apparent T₁_/_₂ (12.0 h) following PO administration of the prodrug **3** (ELQ-695) compared to the shorter T₁_/_₂ (3.44 h) after IV administration of the parent **2** (ELQ-685) is the result of the differences in the elimination rate-limiting process, rather than an actual route-dependent change in elimination. After IV administration of **2** (ELQ-685), the observed T₁_/_₂ reflects the true elimination kinetics, determined by distribution and clearance. In contrast, after oral dosing of the prodrug **3** (ELQ-695), the apparent T₁_/_₂ of **2** (ELQ-685) is determined by the ongoing sustained absorption of the prodrug and metabolic conversion of the prodrug to slowly release the parent drug. Here, the absorption or conversion process of the prodrug and the input of the parent drug is slower than the elimination of the parent drug.

Finally, assuming complete conversion of prodrug **3** (ELQ-695) to **2** (ELQ-685), the estimated apparent percent oral bioavailability (%F) was 167%. The apparent oral bioavailability % F >100% warrants comment. Meaningful determination of oral %F using dose-normalized AUC requires linear pharmacokinetics, that clearance is constant at all concentrations, and that there is a uniform relationship between concentration in plasma and at the site of elimination.^54,55^ Thus, if differences exist between IV and oral dosing in concentration-dependent clearance rates, drug binding, steady state volume of distribution (Vd_ss_), transporter effects, or other factors, AUC-based F calculations will be erroneous, sometimes to a very large degree. Having seen similar results in other experiments (totaling three trials across two rodent species, unpublished data), we are confident that the high apparent %F after oral dosing of **2** (ELQ-695) is the result of some combination of these factors and not experimental or analytical error. While the data support the qualitative statement that actual oral bioavailability is reasonable, any further interpretation would be speculative.

### X-ray crystallography of **2** (ELQ-685) and **3** (ELQ-695)

X-ray crystallographic structures were determined for compound **2** (ELQ-685) and its prodrug **3** (ELQ-695). In order to obtain crystals of sufficient quality for **2** (ELQ-685), a slow evaporation crystallization method was used rather than the relatively rapid crystallization method used to purify the compound for biological studies. The crystals obtained proved to be a DMF cocrystal, which was confirmed by NMR spectroscopy (DMF is absent from the material used for biological studies). X-ray structures of **2** (ELQ-685)+DMF and **3** (ELQ-695) are shown in **Figure 9**, and crystallographic data is presented below. In both molecules, the N1,C1-C9 (quinolone/quinoline) fragments are planar within 0.0362 Å (**3**, ELQ-695) and 0.0133 Å (**2**, ELQ-685). The orientations of the terminal biphenyl groups differ between the two molecules (see **Figure 9**, frames E and F). The dihedral angles between the N1,C1-C9 fragments and the average planes of the biphenyl ring systems are 86.4(1)° and 32.7(3)° in **2** (ELQ-685), and 55.70(4)° and 40.55(8)° in **3** (ELQ-695). The crystal structure of **2** (ELQ-68 includes an additional solvent molecule, DMF. In the crystal packing the molecules of **2** are joined via N-H^…^OH-bonds.

**Figure 9:**
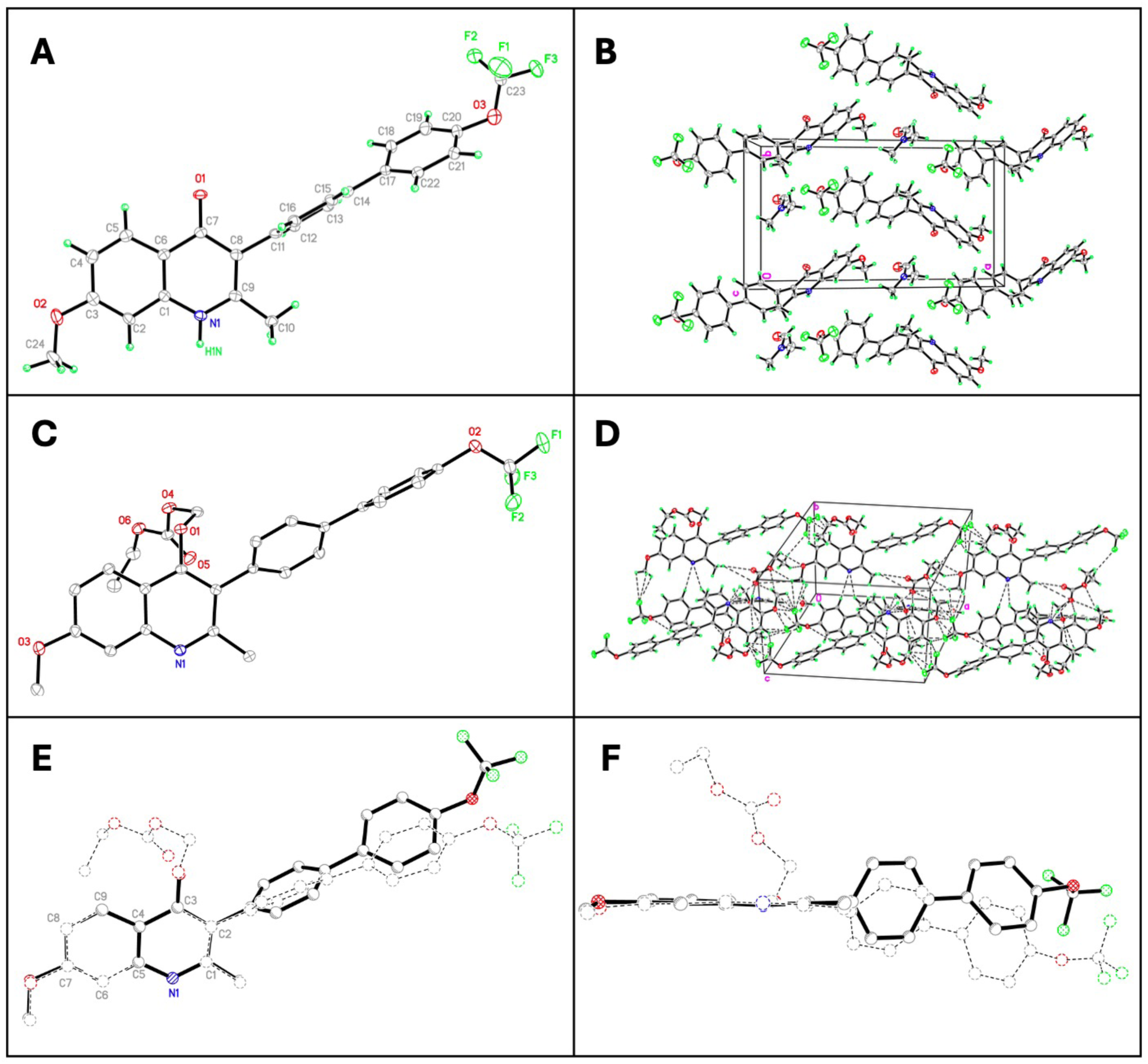
X-ray structures of **2** (ELQ-685) and **3** (ELQ-695). **A**: **2** (ELQ-685), **B**: **2** (ELQ-685) crystalline packing in the presence of DMF, **C**: **3** (ELQ-695), **D**: **3** (ELQ-695) crystalline packing, **E and F**: Two images of **2** (ELQ-685) overlaid with **3** (ELQ-695), showing the differing orientations of the biphenyl ring systems with respect to the quinolone/quinoline fragment.

#### Crystallographic Data for **2** (ELQ-685)+DMF

C_27_H_25_F_3_N_2_O_4_, M = 498.49, 0.16 x 0.09 x 0.06 mm, T = 173(2) K, Monoclinic, space group *Cc*, *a* = 19.172(2) Å, *b* = 10.7079(13) Å, *c* = 12.1896(15) Å, *β* = 101.781(3)°, *V* = 2449.8(5) Å^3^, *Z* = 4, *D*c = 1.352 Mg/m^3^, *μ*(Mo) = 0.106 mm^-1^, F(000) = 1040, 2*θ*_max_ = 50.0°, 13751 reflections, 4300 independent reflections [R_int_ = 0.0418], R1 = 0.0613, wR2 = 0.1765 and GOF = 1.076 for 4300 reflections (329 parameters) with I>2σ(I), R1 = 0.0685, wR2 = 0.1854 and GOF = 1.076 for all reflections, max/min residual electron density +0.967/-0.334 eÅ^-3^.

#### Crystallographic Data for **3** (ELQ-695)

C_28_H_24_F_3_NO_6_, M = 527.48, 0.25 x 0.17 x 0.11 mm, T = 173(2) K, Monoclinic, space group *P2*_1_*/c*, *a* = 16.1429(15) Å, *b* = 12.2957(12) Å, *c* = 13.2638(13) Å, *β* = 107.219(2)°, *V* = 2514.7(4) Å^3^, *Z* = 4, *D*c = 1.393 Mg/m^3^, *μ*(Mo) = 0.112 mm^-1^, F(000) = 1096, 2*θ*_max_ = 56.652°, 26429 reflections, 6269 independent reflections [R_int_ = 0.0282], R1 = 0.0431, wR2 = 0.1127 and GOF = 1.013 for 6269 reflections (439 parameters) with I>2σ(I), R1 = 0.0739, wR2 = 0.1411 and GOF = 1.013 for all reflections, max/min residual electron density +0.341/-0.255 eÅ^-3^.

## Conclusions

6H, 7-methoxy-ELQs including ELQ-298 (**Figure 2**) and compound **2** (ELQ-685) constitute a novel subtype of ELQ compounds to which cross resistance is absent in strains with the genetic mutations that cause resistance to ELQ-300, ELQ-596, and atovaquone. The precise mechanism by which these compounds, and particularly compound **2** (ELQ-685), circumvent resistance is not fully defined, however it is likely due to the manner in which **2** binds to the Q_i_ site and potentially to binding to the Q_o_ site. Similarly to what has been observed for the ELQ-298 in *Toxoplasma gondii*^29,9,28^, compound **2** (ELQ-685) may target the Q_i_ site of *P. falciparum* Cyt*bc*_1_ but avoid a steric clash with the I22L mutation present in the ELQ-300-resistant D1 mutant because **2** lacks a 6-position chlorine atom. This hypothesis is supported by fixed-ratio isobolar experiments showing modest synergy with agents targeting the Q_o_ site but additivity with agents targeting the Q_i_ site. The lack of parasites resistant to **2** (ELQ-685) isolated from resistance selection experiments may also reflect either a higher barrier to developing mutations specific to **2** (ELQ-685) in the Q_i_ site, or inhibition of multiple quinone binding sites. *In silico* docking with a homology model of the *P. falciparum* Cyt*bc*_1_ complex and the CryoEM structure of *T. gondii* Cyt*bc*_1_^28^ demonstrate how ELQs may bind to both the Q_o_ and Q_i_ sites. An analysis of the precise binding of Cyt*bc*_1_ inhibitors is obscured by the limited number of *P. falciparum* isolates with single or multiple resistance mutations due to the technical challenges of reverse genetic manipulation of the mitochondrial DNA of *P. falciparum* and heterologous expression of a functional Cyt*bc*_1_ complex.

Ultimately, the importance of how ELQs bind to Cyt*bc*_1_ will be determined by the ability of *P. falciparum* to develop resistance and whether resistance can be maintained throughout the mosquito life cycle and become widespread. Importantly, numerous studies have demonstrated that cytochrome *b* mutations result in significant fitness costs in the parasite mosquito stages and prevent transmission and propagation of resistance mutations.^56,57^ The propensity of this subseries of ELQs to develop clinically relevant resistance warrants further investigation.

Compound **2** (ELQ-685) exhibits low nanomolar IC_50_ values against *P. falciparum* parasites *in vitro* and respectable *in vivo* efficacy in a murine model of malaria infection when delivered as prodrug **3** (ELQ-695). ED_50_ values for the prodrug ranged from 0.08 to 0.2 mg/kg/day in the standard 4-day test vs. wild type and ATV^R^ and ELQ-300^R^ *P. yoelii* strains, with a non-recrudescence dose of 2.5 mg/kg/day after four daily doses. However, we were unable to attain a single dose cure (SDC) even at high doses of 40 mg/kg. Comparing **2** (ELQ-685) to ELQ-596, the approximately 20-fold difference in the 4-day non-recrudescence dose (NRD) of ELQ-596 (0.12 mg/kg/day as prodrug ELQ-598) *versus* **2** (2.5 mg/kg/day as prodrug **3** (ELQ-695)) is not dissimilar in magnitude to the approximately 10-fold difference between the in vitro potencies of the parent drugs in *P. falciparum*, and possibly may be explainable as an intrinsic difference in potency between the two drugs. But **2** (ELQ-685) does not achieve a single-dose cure (SDC) even at 40-fold the SDC dose of ELQ-596 (1.0 mg/kg as prodrug ELQ-598). Comparing **2** (ELQ-685) to ELQ-300, the *in vitro* IC_50_ is quite similar in *P. falciparum* and the *in vivo* ED_50_, ED_90_, and 4-day NRD (as prodrug ELQ-331) are quite similar as well. But ELQ-300 (as ELQ-331) achieves a SDC at 3 mg/kg, just three times its 4-day NRD. Thus, the lack of SDC observed for **2** (ELQ-685) requires explanation by means other than intrinsic potency differences between **2** (ELQ-685), ELQ-300, and ELQ-596. *In vitro* metabolic stability of **2** (ELQ-685) is very high in the presence of pooled mouse, rat and human liver microsomes, and thus we believe that the lack of SDC is unlikely to be due to metabolic instability. *In vivo* pharmacokinetics studies reveal a respectable bloodstream half-life (T_1/2_) in rats of 6.6 h for **2** (ELQ-685) when given PO as prodrug **3** (ELQ-695). It is worth noting however that this T_1/2_ in rats is significantly shorter than that obtained in mice for ELQ-300 (14.6h in mice when given PO as prodrug ELQ-331) or ELQ-596 (27.4h in mice when given as prodrug ELQ-598).^7,12^ When **2** (ELQ-685) is dosed intravenously, the volume of distribution (Vd_SS_) in rats is also relatively low (0.291 L/kg) compared to that of ELQ-596 in mice (0.78 L/kg), indicating that relatively less **2** (ELQ-685) distributes into the tissues from plasma at equilibrium compared to ELQ-596. We believe that while the parent drug is not significantly metabolized, it is eliminated relatively quickly once the parent drug is released from the prodrug, in part because of its low partitioning into tissues (including red blood cells); however, formation of the parent drug by cleavage of the prodrug occurs much more slowly than has been observed for ELQ-300 prodrug ELQ-331.^58^ We believe that insolubility of **2** (ELQ-685) may play a role such that even at high doses of prodrug it is difficult for the required concentration of parent drug to be maintained in the blood for a sufficiently long time to effect a cure. Efforts to identify derivatives of **2** (ELQ-685) with improved pharmacokinetic properties are currently underway through an extensive structure-activity relationship study that will be presented in an upcoming publication. Future efforts will also focus on improving aqueous solubility and decreasing crystallinity to enhance oral bioavailability, perhaps by varying the promoiety and through formulation and particle-size strategies.^59^

The possibility of using the highly crystalline nature of compound **2** to advantage in formulating a long-acting injectable for pre-exposure prophylaxis against malaria is also considered, especially if further studies continue to indicate a reduced susceptibility to resistance. The combination of low nanomolar potency, equipotency against multidrug resistant strains including a clinical isolate harboring resistance to atovaquone, lack of cytotoxicity against mammalian cells, excellent metabolic stability and a relatively high crystalline character suggest that **2** (ELQ-685) or an analog with improved pharmacokinetics may also prove useful in long-acting injectable (LAI) formulations for mass drug administration efforts toward regional malaria eradication.^60^ In this capacity the compound could be delivered with another antimalarial drug to improve adherence, counter the selection of resistant mutants, and provide sustained protection from disease for 3 to 6 months following a single injection.

ELQs are also active against a variety of other indications,^9,61,62,63,64,65,66,67,68^ and efforts are in progress to examine ELQ-685 and other compounds from our ongoing structure-activity relationship study for activity in other apicomplexan parasites including *T. gondii* and *Babesia* species.

## Experimental Methods

### Synthetic Methods

Unless otherwise stated all chemicals and reagents were from Sigma-Aldrich Chemical Company in St. Louis, MO (USA), Combi-Blocks in San Diego (CA), Fisher Scientific in Waltham (MA), or TCI America, Portland (OR) and were used as received. Melting points were obtained in an Optimelt Automated Melting point system from Stanford Research Systems, Sunnyvale, CA (USA). Reaction progress was monitored using TLC on silica gel plates and/or gas chromatography-mass spectrometry (GC-MS), obtained using an Agilent Technologies 7890B gas chromatograph (30 m, DBS column set at 100°C, 125°C, 150°C, or 200°C for 2 min, then at 30°C/min to 300°C with inlet temperature set at 250°C) with an Agilent Technologies 5977A mass-selective detector operating at 70 eV. Flash chromatography over silica gel columns was performed using either an Isolera One or a Biotage Selekt flash chromatography system from Biotage, Uppsala, Sweden using Biotage HC Sfär silica gel columns. ^1^H, ^13^C, and ^19^F NMR spectra were obtained using a Bruker AMX-400 MHz NMR spectrometer at the Oregon Health & Science University (OHSU) Medicinal Chemistry Core. Chemical shifts are reported in parts per million (ppm), relative to internal (TMS) peak for ^1^H and ^13^C. The NMR raw data were analyzed using iNMR Spectrum Analyst software. HPLC analyses were performed using an Agilent 1260 Infinity instrument with detection at 254 nm, using a Phenomenex Luna® 5μm C8(2) 100 Å reverse phase LC 150 x 4.6 mm column at 40°C, eluting with a gradient of 25%:75% to 10%:80% v:v A:B, where A was 0.05% formic acid in milliQ water and B was 0.05% formic acid in methanol. High resolution accurate mass (HRAM) mass spectrometry was performed by the Bioanalytic Shared Resource/Pharmacokinetics (BSR/PK) Core Facility at Oregon Health & Science University (OHSU) using a Thermo Fisher Scientific Orbitrap IQ-X Tribrid Mass Spectrometer, with electrospray ionization (ESI) and full scan data acquisition from *m/z* 200-2000. For high temperature cyclization (Conrad-Limpach) reactions, the given volumes of Dowtherm A (which expands to a considerably larger volume at its boiling point) are those measured out at room temperature.

#### 7-Methoxy-2-methyl-3-(4’-(trifluoromethoxy)-[1,1’-biphenyl]-4-yl)quinolin-4(1H)-one (2, ELQ-685)

*meta*-Anisidine (1.10 g, 0.0089 mol) was combined with ethyl 3-oxo-2-(4’-(trifluoromethoxy)-[1,1’-biphenyl]-4-yl)butanoate^15,12^ (3.44 g of a 10:1 mol:mol mixture with *para*-toluenesulfonic acid monohydrate, thus 1.0 eq., 3.27 g, 0.0089 mol of ethyl 3-oxo-2-(4’-(trifluoromethoxy)-[1,1’-biphenyl]-4-yl)butanoate and 0.1 eq., 0.17 g, 0.00089 mol of *p*TSA). This mixture was allowed to reflux in benzene (75 mL) under Dean Stark conditions for three days to obtain the Schiff base **1**. The solvent was removed under reduced pressure with warming, and the residue (a stiff, brown oil, **1**) was used without purification or analysis in the ensuing reaction. This material was taken up in hot Dowtherm A (8 mL followed by an additional 7 mL used to rinse the flask) and was added gradually to boiling Dowtherm A (100 mL, 255°C) over the course of 8 minutes. After a total of 11 minutes’ heating, the mixture was allowed to cool, stirring, to room temperature. Hexanes (300 mL) were added with stirring, and the resulting solid was recovered by vacuum filtration, rinsing with excess hexanes followed by acetone (50 mL). The crude product (a cream solid, 1.76 g) was recrystallized from *N,N*-dimethylformamide (15 mL), affording 1.25 g of **2**; a second crop was also recovered from the mother liquor (0.23 g, a total of 1.48 g fine, nearly white crystals; yield 39% over two steps from meta-anisidine, mp: 389.8-392.1°C (dec.), ^1^H-NMR (400 MHz; DMSO-d6): δ 11.51 (s, 1H), 7.99 (d, J = 8.8 Hz, 1H), 7.87-7.83 (m, 2H), 7.71-7.68 (m, 2H), 7.48-7.46 (m, 2H), 7.37-7.34 (m, 2H), 6.93-6.89 (m, 2H), 3.87 (s, 3H), 2.25 (s, 3H); ^19^F-NMR (376 MHz; DMSO): δ -56.7. HPLC analysis showed >99% purity. HRMS calculated for C_24_H_18_F_3_NO_3_ [M + H]+ = 426.13115, observed for [M + H]+ = 426.13120).

#### Ethyl (((7-methoxy-2-methyl-3-(4’-(trifluoromethoxy)-[1,1’-biphenyl]-4-yl)quinolin-4-yl)oxy)methyl) carbonate (**3**, ELQ-695)

To a stirred mixture of 7-methoxy-2-methyl-3-(4’-(trifluoromethoxy)-[1,1’-biphenyl]-4-yl)quinolin-4(1H)-one (ELQ-685; 0.45 g, 0.0011 mol), tetrabutyl ammonium iodide (2.0 eq., 0.0022 mol, 0.81 g), and anhydrous potassium carbonate (2.0 eq., 0.0022 mol, 0.30 g) in *N,N*-dimethylformamide (17 mL) was added chloromethyl ethyl carbonate (2.0 eq., 0.0022 mol, 0.30 g). This mixture was allowed to heat at 60°C for 21 hours. The cooled reaction mixture was vacuum filtered to remove solids, and the filtrate was concentrated under reduced pressure with heating. The residue was taken up in ethyl acetate (25 mL), followed by vacuum filtration to remove precipitate. The filtrate was adsorbed onto silica and purified by flash column chromatography on silica gel, eluting with a gradient of 100% hexanes to 68/32 v/v hexanes/ethyl acetate. The desired product was obtained as a pale yellow oil that crystallized to a white solid upon standing (0.20g, yield 34%, Rf = 0.32, 6:4 v:v hexanes:ethyl acetate, silica; mp: 111.0-112.0°C, ^1^H-NMR (400 MHz; CDCl3): δ 7.96 (d, J = 9.2 Hz, 1H), 7.71-7.68 (m, 4H), 7.50-7.47 (m, 2H), 7.39 (d, J = 2.5 Hz, 1H), 7.35-7.33 (m, 2H), 7.17 (dd, J = 9.1, 2.5 Hz, 1H), 5.33 (s, 2H), 4.04 (q, J = 7.1 Hz, 2H), 3.97 (s, 3H), 2.55 (s, 3H), 1.16 (t, J = 7.1 Hz, 3H), ^19^F-NMR (376 MHz; CDCl3): δ -57.8 (s). HPLC analysis showed 98.6% purity. HRMS calculated for C_28_H_24_F_3_NO_6_ [M + H]+ = 528.16284, observed for [M + H]+ = 528.16287).

##### X-ray Crystallography

X-ray diffraction intensities for **2** (ELQ-685) and **3** (ELQ-695) were collected at 173 K on a Bruker Apex2 single crystal diffractometer using MoKα radiation, 0.71073 Å. Space groups were determined based on systematic absences. Absorption correction was applied by SADABS.^69^ Structures were solved by direct methods and Fourier techniques and refined on *F*^2^ using full matrix least-squares procedures. All non-H atoms were refined with anisotropic thermal parameters. H atoms in **3** (ELQ-695) were located on the residual density map and refined with isotropic thermal parameters. H atoms in **2** (ELQ-685) were treated in the calculated positions except for the H atom at the N atom involved in H-bonding, which was found on the residual density map and refined with isotropic thermal parameters. The structure of **2** (ELQ-685) was determined in a non-centrosymmetric space group *Cc*. The Flack parameter was 0.0(4). All calculations were performed by the Bruker SHELXL-2014/7 package.^70^

##### Modeling

The structure of the *Plasmodium falciparum* Cyt*bc*_1_ was homology modeled using the experimentally determined cryo-electron microscopy (cryo-EM) structure of the *Toxoplasma gondii* Cyt*bc*_1_ complex (PDB ID: 9I4X)^28^ as a structural template. Lipid molecules resolved in the template structure, including phosphatidylcholine (PC1) and cardiolipin (CDL) located adjacent to the Q_i_ inhibitor binding cavity, were spatially mapped and incorporated into the corresponding positions of the PfCyt bc₁ model to preserve the native lipid microenvironment surrounding the inhibitor binding site. Homology model construction and structural preparation were performed using Molecular Operating Environment software (MOE^31^; Chemical Computing Group). Ionizable residues were assigned appropriate protonation states at physiological pH (7.0) based on predicted pKₐ values and local interaction networks, with acidic and basic side chains selectively protonated or deprotonated accordingly. Structure-based protein–ligand docking was conducted using the genetic algorithm (GA) search strategy implemented in Genetic Optimization for Ligand Docking software (GOLD; Cambridge Crystallographic Data Centre, CCDC)^32^. For each ligand, 50 initial conformers were generated to sample conformational space and subsequently energy-minimized using the AMBER ff10 force field^33^. The resulting docked protein-ligand complexes were scored using the default GOLD empirical scoring function, which estimates binding fitness using interaction terms optimized for GA-driven pose selection. To evaluate the contribution of lipids to inhibitor stabilization at the Q_i_ site, docking simulations were performed under two conditions: (i) in the presence of PC1 and CDL, and (ii) after removal of lipid molecules from the template-derived model. This comparative strategy was designed to assess the role of lipids in modulating inhibitors pose stability and binding fitness at the Q_i_ cavity.

##### *In Vitro* Metabolic Stability Assay

To investigate the metabolic stability of selected ELQs, the compounds were incubated at 37°C and 1 μM concentration in liver microsomes from multiple species (Corning) for 45 minutes at a protein concentration of 0.5 mg/mL in potassium phosphate buffer at pH 7.4 containing 1.0 mM EDTA. The metabolic reaction was initiated by addition of NADPH and quenched with ice-cold acetonitrile at 0, 5, 15, 25, and 45 minutes. The progress of compound metabolism was followed by LC-MS/MS (ESI positive ion, LC-MS/MS-034(API-6500+) using a C_18_ stationary phase (ACQUITY UPLC BEH C_18_ (2.1 Å∼ 50 mm, 1.7 μm)) and a MeOH/water mobile phase containing 0.25% formic acid and 1 mM ammonium acetate. Imipramine was used as internal standard, and ketanserin was used as a control drug with intermediate stability. Concentration versus time data for each compound were fitted to an exponential decay function to determine the first-order rate constant for substrate depletion, which was then used to calculate the degradation half-life (t_1/2_) and predicted intrinsic clearance value (Cl_int_) from an assumed murine hepatic blood flow of 90 mL/min/kg. This work was performed by a contract research organization.

##### Plasmodium falciparum Culture

Laboratory strains of *P. falciparum* were cultured in human erythrocytes by standard methods. The parasites were grown in culture medium with fresh human erythrocytes maintained at 2% hematocrit at 37°C in low-oxygen conditions (5% O_2_, 5% CO_2_, 90% N_2_). The culture medium was RPMI 1640 supplemented with 25 mM Hepes buffer and 2 mM L-glutamine. To this mixture were added glucose (1 g/L), sodium bicarbonate (2 g/L), Albumax II (5 g/L), hypoxanthine (45 mg/L), and gentamicin sulfate (58 mg/liter). Cultures were maintained at less than 10% parasitemia by transfer of infected cells to fresh erythrocytes and culture medium every 3 or 4 days. The *P. falciparum* strains used in these experiments include the following: D6 (MRA-285/BEI Resources, deposited by Dr. Dennis Kyle) with modest resistance to mefloquine but generally drug sensitive; Dd2 (MRA-150/BEI Resources, deposited by Dr. David Walliker) with resistance to chloroquine, mefloquine and pyrimethamine; D1 is a subclone of Dd2 that was selected for resistance to ELQ-300, and Tm90-C2B was isolated from a patient enrolled in an atovaquone clinical trial in Thailand upon recrudescence after cessation of drug treatment (obtained from Drs. Dennis Kyle and Victor Melendez, WRAIR).

##### *In vitro* drug susceptibility assays – *P. falciparum*

*In vitro* antiplasmodial activity was assessed using a published SYBR Green I fluorescence-based method.^44^ The compounds were added to 96-well plates using 2-fold serial dilutions in complete medium. The initial dose range was from 0.24 nM to 250 nM. Asynchronous *P. falciparum* parasites were diluted with uninfected erythrocytes and added to the wells to give a final culture volume of 100µl at 2% hematocrit and 0.2% parasitemia. The plates were incubated for 72 h at 37°C. The parasites were then lysed by adding 100µl of SYBR green I lysis buffer containing 0.2 µl/mL SYBR green I dye (10,000X) in 20mM Tris (pH 7.5), 5mM EDTA, 0.008% (wt/vol) saponin, and 0.08% (vol/vol) Triton X-100. The plates were incubated at room temperature for an hour in the dark. The fluorescence signal, correlating to parasite DNA, was measured using a SpectraMax iD3 iD3 Multi-Mode Microplate Reader, with excitation and emission wavelength bands centered at 490 and 525 nm, respectively. The 50% inhibitory concentrations (IC_50_) were determined by non-linear regression analysis using GraphPad Prism software. Compounds were assayed in quadruplicate, and the results were averaged during analysis to give a final IC_50_ value together with standard deviations and 95% confidence intervals. Atovaquone and ELQ-300 were used as internal controls to verify cross-resistance and parasite strain integrity. If the IC_50_ value fell outside of the initially tested range, then the range was adjusted up or down and the assay was repeated twice. IC_50_ values were confirmed by assaying the compounds a second time on a different day either in duplicate or in quadruplicate.

##### In vitro synergy studies against blood-stage P. falciparum

The *in vitro* activity of combinations of ELQ-685 with ELQ-300, ELQ-400, ELQ-596, atovaquone, and proguanil was assessed by isobolar analysis using a fixed-ratio strategy.^37,36,35,38^ Drugs were diluted in fixed ratios (4:1, 3:2, 2:3, and 1:4) using starting concentrations to allow for well-defined dose-response curves for each combination and for the intrinsic value for the two drugs alone. In each case, the 50% inhibitory concentration (IC50) data were generated as described above, and fractional inhibitory concentrations (FICs) were then calculated using the following equations: FIC (A) = IC_50_ of drug A in combination/IC_50_ of drug A alone; FIC (B) = IC_50_ of drug B in combination/IC_50_ of drug B alone; FIC index = FIC (A) + FIC (B). Isobolograms were constructed by plotting a pair of FICs for each combination. A straight diagonal line (FIC index = 1) indicates an additive effect of the two drugs, a concave curve (FIC index <1) indicates synergy of the combination, and a convex curve (FIC index >1) indicates antagonism. Experiments were performed in two strains of *Plasmodium falciparum*, D6 and Dd2. All isobolograms were generated using Microsoft Excel (version 16.66.1).

##### Mitochondrial Toxicity

Human Foreskin Fibroblasts (Primary Dermal Fibroblast Normal/HFF; Human Neonatal, ATCC #PCS-201-010) were acquired from ATCC (PCS-201-010). HFF cells were routinely cultured in complete in Dulbecco’s Modified Eagle Media (DMEM) with 4.5g/L D-glucose, L-glutamine, and 110mg/mL sodium pyruvate (Gibco) and supplemented with 10% Fetal Clone 1 serum (Hyclone), 50U/mL penicillin (Gibco), 50µL/mL streptomycin (Gibco), and 1x GlutaMAX (Gibco). For studies to investigate the potential for mitochondrial toxicity by selected test agents the medium contained galactose rather than glucose to force the cells to produce ATP through oxidative phosphorylation, which in turn makes them sensitive to mitochondrial toxicants. HFF cells were added to each well of a 384-well plate with complete medium and the cells were incubated at 37°C in a humidified atmosphere having 5% CO_2_ until a confluent monolayer had been reached in each well across the plate. After this period the culture medium was removed, and the cells were shifted to either glucose- or galactose-containing medium with test compounds at concentrations ranging from 0 to 10µM. Compound dilutions were prepared from DMSO stocks. All plates were incubated for 72 hours at 37°C. After incubation, the contents of each well were removed and 20µl of CellTiterGlo 2.0 reagent mix was added to each well. The plates were shaken at 600 rpm for 10 minuites protected from the light, and the luminescence signal was then allowed to develop and stabilize at room temperature for 15 minutes. At this point the plates were read on a luminometer (SpectraMax® iD3 Multi-Mode Microplate Reader) and the data processed to yield the percent decrease in ATP production relative to no-drug control values. These values reflect the potential damage caused by mitochondrial toxicants due to reduced intracellular ATP levels caused by interference with the human mitochondrial electron transport chain. Assays were set up in quadruplicate with 3 replicates. Rotenone was used as a positive control for mitochondrial toxicity.

##### Purification of bovine mitochondria for assessment of the inhibition of bovine Cyt*bc*_1_ activity

Mitochondrial isolation from bovine heart was carried out using the protocol described by Liao *et al.*^45^ with slight modifications.^46^ Briefly, a heart was obtained at slaughter and kept on ice during transport. It was cleaned of connective tissue, cut into 3 cm cubes, washed with washing solution (0.15 M KCl), and passed through a commercial meat grinder. Ground tissue was suspended in sucrose buffer (0.25 M sucrose, 10 mM Tris, pH 7.6) at a ratio of 200 mL buffer to 100 g tissue. The suspension was further homogenized in a Waring blender (30 s on, 10 s off, 30 s on, high speed), after which the pH of the suspension was adjusted to 7.5 with 1 M Tris. The homogenate was centrifuged to remove cell debris (1000 g, 10 min, 4°C in Beckman Allegra 6R, GH-3.8 rotor) and the supernatant filtered through two layers of cheesecloth. The filtrate was centrifuged (26,000 g, 30 min, 4°C, Beckman L7 ultracentrifuge, Ti70 rotor), the pellet resuspended in 45 mL sucrose buffer and then lysed by two passes of nitrogen cavitation (Parr Instrument Company 4639 cell disruption vessel, 2300 psi). The lysate was again centrifuged (26,000 g, 30 min, 4°C) and the supernatant removed. The resulting pellet was resuspended in storage buffer (50 mM tricine, 100 mM KCl, 2mM NaN_3_, 2% *N*-dodecyl-β-D-maltoside, 30% glycerol, pH 8.0) and the protein concentration determined by the bicinchoninic acid method (Thermo Scientific) prior to aliquoting, rapid-freezing in an ethanol/dry ice bath, and storing at -80°C. The stock protein concentration was 3.85 mg/mL.

##### *In Vivo* Efficacy against Murine Malaria

The *P. yoelii* 4-day test monitors suppression of patent infection in female CF1 mice. The test began with the inoculation (*iv*) of parasitized erythrocytes (3.5 x 10^4^/*P. yoelli*) (from a donor animal) on the first day of the experiment (D0). After 24 hours, test compounds (including **2** (ELQ-685), prodrug **3** (ELQ-695), or **16** (ELQ-871)) were administered daily by gavage for 4 successive days, including vehicle-only controls. Compound **2** was initially tested at doses of 0.03, 0.1, 0.3, 1.0, and 3.0 mg/kg/day. Compound **3** was initially tested at dosages of 0.037, 0.12, 0.37, 1.2, 3.7, and 7.5 mg/kg/day (equivalent to doses of 0.03, 0.1, 0.3, 1.0, 3.0, and 6.0 mg/kg/day of parent drug). Compound **16** was tested at 5, 10, and 20 mg/kg/day. After completion of drug treatment, a blood sample was collected (by pricking the tail vein) for determination of parasite burden beginning on the day after the final dose (D5). Percent parasitemia was assessed by direct microscopic analysis of Giemsa-stained blood smears. Compound activity was recorded as % suppression of parasite burden relative to drug-free controls. Animals with observable parasitemia following the experiment were euthanized; animals cleared of parasites from the bloodstream were observed daily with assessment of parasitemia performed weekly until day 30, at which point the animal(s) were scored as cured of infection. Typically, the percentage parasitemia in untreated control animals on Day 5 of the 4-day test is between 20 and 25%. Non-linear regression analysis was used for objective determination of ED_50_’s and ED_90_’s from the accumulated data as well as the Non-Recrudescence Dose (NRD). The 4-day test protocol was reviewed and approved by the local IACUC board at the Portland VA Medical Center (IRBNET #1860997-9/Local IACUC #6387). Experiments were performed with 4 mice per group to ensure statistical accuracy. For ELQ-695, ED50 and ED90 were also determined in mice infected with *P. yoelii* strains resistant to ATV and ELQ-300, isolated as described previously.^38^ For that experiment, ELQ-695 was tested at dosages of 0.1, 0.15, 0.2, 0.3, 0.4, and 2.5 mg/kg/day (as parent drug equivalents). To confirm that the strains used still contained the mutations described previously, genetic sequencing was performed. Genomic DNA was isolated from resistant and sensitive *P. falciparum* cultures using a Qiagen DNeasy Blood and Tissue kit. The cytochrome *b* gene was amplified by PCR using primers MGO-101 (5ʹ-CAGACGCTTTAAATGGATGGAA-3ʹ) and MGO-102 (5ʹ-CGGCTGAGCATGTAAATCCG-3ʹ), yielding a 1404 bp product. The PCR product was sequenced by Sanger sequencing (Eurofins Genomics LLC) using the same primer pair, and the resulting sequence was aligned to the published P. falciparum Cyt*bc*_1_ reference sequence from PlasmoDB using SnapGene.

##### *In Vivo* Single-Dose Efficacy against Murine Malaria

The effectiveness of **3** (ELQ-695) was assessed vs. the blood stage infection for single dose cures. Mice were infected iv with 3.5 x10^4^ *P. yoelii* infected RBCs as described for the 4-day test above. Compound administration occurred on the day after inoculation (Day 1). Test agents were dissolved in PEG-400 and administered *ig* once. On the 5th day blood films were prepared and % parasitemia was assessed. Animals remaining parasite-free for 30 days after compound administration were considered cured. The dosing range was: 3.0, 10, 20, 30, 40 mg/kg (as parent drug equivalents), including a control. Experiments were performed with 4 mice per group to ensure statistical accuracy. The reported parameter for these studies is the lowest single dose that provides a cure to all 4 animals in the group.

##### Pharmacokinetic studies

Pharmacokinetic studies of **3** (ELQ**-**695) and **2** (ELQ-685) in male rats were performed by a contract research organization. The male SD rats were 220-230 g and 6-8 weeks old at the start of the study. The *in vivo* PK properties of prodrug **3** (ELQ**-**695) and its active metabolite **2** (ELQ-685) were evaluated following PO (10 mg/kg of **3** (ELQ**-**695), an equivalent dose of 8.06 mg/kg of **2** (ELQ-685)) and IV (0.3 mg/kg of **2** (ELQ-685)). The vehicle used for PO dosing was PEG-400 and the formulation used for IV administration was composed of 10% DMSO, 10% Kolliphor HS15, and 80 % saline. Animals had free access to food and water during the study. Following drug administration, the animals were manually restrained at the designated timepoints, and approximately 150 µl of blood was withdrawn from the animals via jugular vein into K_2_EDTA tubes. Blood samples were placed on wet ice and centrifuged (3000 g, 5 min, 4°C) within 15 minutes to obtain plasma. Plasma samples were stored at approximately -70 °C until analysis. For LC-MS analysis, an aliquot of 30 mL of plasma was mixed with 200 mL of diclofenac, 40 ng/mL, in wet-ice cold acetonitrile. The mixture was vortexed for 1 min, centrifuged at 5800 rpm for 10 min, and the supernatant was used for LC-MS/MS analysis. For PO administration, samples were taken at 15, 30 min., and 1, 2, 4, 8, 24, 48, 72, and 96 h. For IV administration, samples were taken at 2, 5, 15, 30 min, and 1, 2, 4, 8, 24, and 36 h. The plasma concentrations of **3** (ELQ**-**695) and **2** (ELQ-685) were analyzed by a validated LC-MS/MS method using a Triple Quad 6500 instrument equipped with a Waters AQUITY HSS T3 C18 column (2.1 x 50 mm, 1.8 µm). Separation was performed by reverse phase chromatography with the following conditions: Mobile Phase A: H_2_O-0.025% formic acid (FA)-1mM NH_4_OAc and Mobile Phase B: MeOH-0.025 %FA-1mM NH_4_OAc with a gradient (%B) of 10% (0.15 minutes), 50% (0.40 minutes), 95% (1.80 minutes), 95% (2.40 minutes), 10% (2.41 minutes) and stop (2.80 minutes). Diclofenac was used as an internal standard. The flow rate was 0.60 mL/min, and the column separation temperature was set to 60 °C. Under these conditions, the retention times for **3** (ELQ**-**695), **2** (ELQ-685), and diclofenac were 2.31 min, 1.91 min, and 1.72 min, respectively, with an LLOQ (lower limit of quantification of 0.5 ng/mL). Concentration vs. time profiles were analyzed using Phoenix® WinNonLin® version 8.5. The AUC ratio for **3** (ELQ-695) to **2** (ELQ-685) and the absolute bioavailability (F) are calculated according to the following equations:

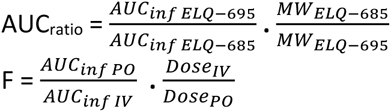

MW is the molecular weight. The molecular weights for **2** (ELQ-685) and **3** (ELQ**-**695) are 425 g/mol and 527 g/mol, respectively.

## ABBREVIATIONS

Ac_2_O: Acetic anhydride
AcOH: Glacial acetic acid
ATV: atovaquone
ATV^R^: atovaquone-resistant
AUC₀_–inf_: exposure (area under the curve from zero to infinity)
CHCl_3_: Chloroform
CL: intrinsic clearance
C_max_: maximum plasma concentration
cryo-EM: cryo-electron microscopy
Cyt*bc*_1_: cytochrome *bc*_1_
dec.: decomposition
DCM: Dichloromethane
(dec.): Decomposition during melting
DMF: *N,N-*dimethylformamide
ELQ: Endochin-like quinolone
ELQ-300^R^: resistant to ELQ-300
ETC: electron transport chain
%F: apparent oral bioavailability
GC-MS: Gas chromatography-mass spectroscopy
HFF: human foreskin fibroblasts
HMDS: hexamethyldisilazane
HRAM: High-resolution accurate mass spectrometry
HRMS: High-resolution mass spectrometry
KOAc: potassium acetate
LiHMDS: lithium hexamethyldisilazide
*m*CPBA: meta-Chloroperbenzoic acid
MOE: molecular operating environment
MRT: mean residence time
mp: Melting point
NMR: Nuclear magnetic resonance spectroscopy
Pd(dppf)Cl_2_: [1,1’-bis(Diphenylphosphino)ferrocene]dichloropalladium (II)
*P. falciparum*: Plasmodium falciparum
PK: pharmacokinetics
*p*TSA: *para-*toluenesulfonic acid
*p*TsOH·H_2_O: *para*-toluenesulfonic acid monohydrate
*P. yoelii*: Plasmodium yoelii
*Py^ATV-R^*: atovaquone-resistant *P. yoelii*
*Py^300-R^*: ELQ-300-resistant *P. yoelii*
POCl_3_: Phosphorus oxychloride
Q_i_: hydroquinone reduction site on cytochrome *bc*_1_
Q_o_: quinolone oxidation site on cytochrome *bc*_1_
T_1/2_: elimination half life
TBAI: Tetrabutylammonium iodide
THF: tetrahydrofuran
*T. gondii*: *Toxoplasma gondii*
TLC: Thin layer chromatography
VA: Veterans Affairs
Vd_ss_: steady-state volume of distribution
yDHODH: yeast dihydroörotate dehydrogenase

## Acknowledgements

This project was supported with funds from the United States Department of Veterans Affairs, Veterans Health Administration, Office of Research and Development Program Award number 2I01BX003312 (M.K.R.). M.K.R. is a recipient of a VA Research Career Scientist Award (14S-RCS001). Research reported in this publication was also supported by the US National Institutes of Health under award numbers R01AI100569 (MKR/ABV), R01AI141412 (MKR), R01AI179949 (MKR as co-I), R01AI182513 (MKR/ABV/SK as co-PIs) and by the U.S. Department of Defense Peer Reviewed Medical Research Program (PR231746) (MKR as co-PI). This work was also funded by Career Development Award BX002440 and VA Merit Review Award BX004522 to JSD from the US Department of Veterans Affairs Biomedical Laboratory Research and Development. Dr. Holland Alday receives support from the VA’s Career Development Program Award # IK2BX004940. Dr. Vaidya’s lab receives additional support from the NIH/NIAID 5R01AI028398-30 (ABV) and he and Dr. Kortagere also receive support from NIH/NIAID R01 AI154499 (multi-PI’s SK and ABV). The authors would like to acknowledge the contributions of the OHSU Medicinal Chemistry Core for NMR support (Research Resource ID: SCR_019048). We would also like to acknowledge the Murdock Charitable Trust for providing instrument funding for the BSR/PK Core Facility (BSR/PK Core Research Resource Identifier RRID:SCR_009963).

## References

(1) Organization, W. H. World Malaria Report 2025: Addressing the threat of antimalarial drug resistance; World Health Organizatiojn, Geneva, Switzerland, 2025.

(2) Alharbi, B. F.; Ahmed, M. A. Malaria in the 21st Century: Global Disease Burden, Epidemiological Insights, and Strategic Control Approaches. Biology (Basel) 2026, 15 (7). DOI: 10.3390/biology15070575 From NLM.

(3) Shukla, S.; Mani, A. The evolving threat of drug-resistant malaria in a globalized world. Int J Antimicrob Agents 2025, 66 (6), 107643. DOI: 10.1016/j.ijantimicag.2025.107643 From NLM.

(4) Theodoridis, L.; Carvalho, T. G. Antimalarial drug resistance and drug discovery: learning from the past to innovate the future. Int J Parasitol Drugs Drug Resist 2025, 28, 100602. DOI: 10.1016/j.ijpddr.2025.100602 From NLM.

(5) Williamson, T.; Adderley, J.; Quinn, K.; Clark, T. G.; Lewin, S. R.; Doerig, C. A timeline of reckoning: Tracking the historical rise of antimicrobial resistance across HIV, TB, and malaria. J Glob Antimicrob Resist 2025, 44, 420–431. DOI: 10.1016/j.jgar.2025.07.014 From NLM.

(6) Salzer, W. T., H.; Andersag, A. Über einen neuen, gegen Vogelmalaria wirksamen Verbindungstypus. Chemische Berichte 1948, 81, 12–19.

(7) Nilsen, A.; LaCrue, A. N.; White, K. L.; Forquer, I. P.; Cross, R. M.; Marfurt, J.; Mather, M. W.; Delves, M. J.; Shackleford, D. M.; Saenz, F. E.; Morrisey, J. M.; Steuten, J.; Mutka, T.; Li, Y.; Wirjanata, G.; Ryan, E.; Duffy, S.; Kelly, J. X.; Sebayang, B. F.; Zeeman, A. M.; Noviyanti, R.; Sinden, R. E.; Kocken, C. H. M.; Price, R. N.; Avery, V. M.; Angulo-Barturen, I.; Jiménez-Díaz, M. B.; Ferrer, S.; Herreros, E.; Sanz, L. M.; Gamo, F. J.; Bathurst, I.; Burrows, J. N.; Siegl, P.; Guy, R. K.; Winter, R. W.; Vaidya, A. B.; Charman, S. A.; Kyle, D. E.; Manetsch, R.; Riscoe, M. K. Quinolone-3-diarylethers: a new class of antimalarial drug. Sci Transl Med 2013, 5 (177), 177ra137. DOI: 10.1126/scitranslmed.3005029 From NLM.

(8) Nilsen, A.; Miley, G. P.; Forquer, I. P.; Mather, M. W.; Katneni, K.; Li, Y.; Pou, S.; Pershing, A. M.; Stickles, A. M.; Ryan, E.; Kelly, J. X.; Doggett, J. S.; White, K. L.; Hinrichs, D. J.; Winter, R. W.; Charman, S. A.; Zakharov, L. N.; Bathurst, I.; Burrows, J. N.; Vaidya, A. B.; Riscoe, M. K. Discovery, synthesis, and optimization of antimalarial 4(1H)-quinolone-3-diarylethers. J Med Chem 2014, 57 (9), 3818–3834. DOI: 10.1021/jm500147k From NLM.

(9) McConnell, E. V.; Bruzual, I.; Pou, S.; Winter, R.; Dodean, R. A.; Smilkstein, M. J.; Krollenbrock, A.; Nilsen, A.; Zakharov, L. N.; Riscoe, M. K.; Doggett, J. S. Targeted Structure-Activity Analysis of Endochin-like Quinolones Reveals Potent Qi and Qo Site Inhibitors of Toxoplasma gondii and Plasmodium falciparum Cytochrome bc(1) and Identifies ELQ-400 as a Remarkably Effective Compound against Acute Experimental Toxoplasmosis. ACS Infect Dis 2018, 4 (11), 1574–1584. DOI: 10.1021/acsinfecdis.8b00133 From NLM.

(10) Stickles, A. M.; de Almeida, M. J.; Morrisey, J. M.; Sheridan, K. A.; Forquer, I. P.; Nilsen, A.; Winter, R. W.; Burrows, J. N.; Fidock, D. A.; Vaidya, A. B.; Riscoe, M. K. Subtle changes in endochin-like quinolone structure alter the site of inhibition within the cytochrome bc1 complex of Plasmodium falciparum. Antimicrob Agents Chemother 2015, 59 (4), 1977–1982. DOI: 10.1128/aac.04149-14 From NLM.

(11) Karunakaran, D.; Mutyam, S. K.; Fu, M.; Chen, J.; Pham, K. H. N.; Pou, S.; Winter, R. W.; Nilsen, A.; Dodean, R. A.; Smilkstein, M. J.; Riscoe, M. K.; Shankar, G. Long-acting intramuscular injections of ELQ-331, an antimalarial agent. Eur J Pharm Sci 2024, 198, 106795. DOI: 10.1016/j.ejps.2024.106795 From NLM.

(12) Pou, S.; Winter, R. W.; Dodean, R. A.; Liebman, K.; Li, Y.; Mather, M. W.; Nepal, B.; Nilsen, A.; Handford, M. J.; Riscoe, T. M.; Laxson, S.; Kirtley, P. J.; Aleshnick, M.; Zakharov, L. N.; Kelly, J. X.; Smilkstein, M. J.; Wilder, B. K.; Kortagere, S.; Vaidya, A. B.; Alday, P. H.; Doggett, J. S.; Riscoe, M. K. 3-Position Biaryl Endochin-like Quinolones with Enhanced Antimalarial Performance. ACS Infect Dis 2024, 10 (7), 2419–2442. DOI: 10.1021/acsinfecdis.4c00140 From NLM.

(13) Lamb, I. M.; Okoye, I. C.; Mather, M. W.; Vaidya, A. B. Unique Properties of Apicomplexan Mitochondria. Annu Rev Microbiol 2023, 77, 541–560. DOI: 10.1146/annurev-micro-032421-120540 From NLM.

(14) Painter, H. J.; Morrisey, J. M.; Mather, M. W.; Vaidya, A. B. Specific role of mitochondrial electron transport in blood-stage Plasmodium falciparum. Nature 2007, 446 (7131), 88–91. DOI: 10.1038/nature05572 From NLM.

(15) Pou, S.; Dodean, R. A.; Frueh, L.; Liebman, K. M.; Gallagher, R. T.; Jin, H.; Jacobs, R. T.; Nilsen, A.; Stuart, D. R.; Doggett, J. S.; Riscoe, M. K.; Winter, R. W. A New Scalable Synthesis of ELQ-300, ELQ-316, and other Antiparasitic Quinolones. Org Process Res Dev 2021, 25 (8), 1841–1852. DOI: 10.1021/acs.oprd.1c00099 From NLM.

(16) Limpach, L. C., M. Synthesen von Chinolinderivaten mittelst Acetessigester. Berichte der deutschen chemischen Gesellschaft 1887, 20 (1), 944–948.

(17) Limpach, L. C., M. ynthese von Chinolinderivaten mittelst Acetessigester. Berichte der deutschen chemischen Gesellschaft 1891, 24 (2), 2990–2992.

(18) Reynolds, G. A. H., C. R. Ethyl β-anilinocrotonate. Organic Syntheses Collective Volume 1955, 3, 374–375.

(19) Reynolds, G. A. H., C. R. 2-Methyl-4-hydroxyquinoline. Organic Syntheses Collective Volume 1955, 3, 593–594.

(20) Woo Chun, M.; Kim Olmstead, K.; Suck Choi, Y.; Ock Lee, C.; Lee, C.-K.; Hyup Kim, J.; Lee, J. Synthesis and biological activities of truncated acridone: Structure-activity relationship studies of cytotoxic 5-hydroxy-4-quinolone. Bioorganic & Medicinal Chemistry Letters 1997, 7 (7), 789–792. DOI: 10.1016/S0960-894X(97)00117-0.

(21) Frueh, L.; Li, Y.; Mather, M. W.; Li, Q.; Pou, S.; Nilsen, A.; Winter, R. W.; Forquer, I. P.; Pershing, A. M.; Xie, L. H.; Smilkstein, M. J.; Caridha, D.; Koop, D. R.; Campbell, R. F.; Sciotti, R. J.; Kreishman-Deitrick, M.; Kelly, J. X.; Vesely, B.; Vaidya, A. B.; Riscoe, M. K. Alkoxycarbonate Ester Prodrugs of Preclinical Drug Candidate ELQ-300 for Prophylaxis and Treatment of Malaria. ACS Infect Dis 2017, 3 (10), 728–735. DOI: 10.1021/acsinfecdis.7b00062 From NLM.

(22) Bennett, T. N.; Kosar, A. D.; Ursos, L. M.; Dzekunov, S.; Singh Sidhu, A. B.; Fidock, D. A.; Roepe, P. D. Drug resistance-associated pfCRT mutations confer decreased Plasmodium falciparum digestive vacuolar pH. Mol Biochem Parasitol 2004, 133 (1), 99–114. DOI: 10.1016/j.molbiopara.2003.09.008 From NLM.

(23) Cravo, P. V.; Carlton, J. M.; Hunt, P.; Bisoni, L.; Padua, R. A.; Walliker, D. Genetics of mefloquine resistance in the rodent malaria parasite Plasmodium chabaudi. Antimicrob Agents Chemother 2003, 47 (2), 709–718. DOI: 10.1128/aac.47.2.709-718.2003 From NLM.

(24) Fisher, N.; Abd Majid, R.; Antoine, T.; Al-Helal, M.; Warman, A. J.; Johnson, D. J.; Lawrenson, A. S.; Ranson, H.; O’Neill, P. M.; Ward, S. A.; Biagini, G. A. Cytochrome b mutation Y268S conferring atovaquone resistance phenotype in malaria parasite results in reduced parasite bc1 catalytic turnover and protein expression. J Biol Chem 2012, 287 (13), 9731–9741. DOI: 10.1074/jbc.M111.324319 From NLM.

(25) Siegel, S.; Rivero, A.; Kyle, D. Molecular basis of extreme resistance in Plasmodium falciparum to atovaquone and other mitochondrial inhibitors. Malar J 2014, 13 (Suppl 1), P81. DOI: 10.1186/1475-2875-13-s1-p81.

(26) Suswam, E.; Kyle, D.; Lang-Unnasch, N. Plasmodium falciparum: the effects of atovaquone resistance on respiration. Exp Parasitol 2001, 98 (4), 180–187. DOI: 10.1006/expr.2001.4639 From NLM.

(27) Schwöbel, B.; Alifrangis, M.; Salanti, A.; Jelinek, T. Different mutation patterns of atovaquone resistance to Plasmodium falciparum in vitro and in vivo: rapid detection of codon 268 polymorphisms in the cytochrome b as potential in vivo resistance marker. Malar J 2003, 2, 5. DOI: 10.1186/1475-2875-2-5 From NLM.

(28) MacLean, A. E.; Shikha, S.; Ferreira Silva, M.; Gramelspacher, M. J.; Nilsen, A.; Liebman, K. M.; Pou, S.; Winter, R. W.; Meir, A.; Riscoe, M. K.; Doggett, J. S.; Sheiner, L.; Mühleip, A. Structure, assembly and inhibition of the Toxoplasma gondii respiratory chain supercomplex. Nat Struct Mol Biol 2025, 32 (8), 1424–1433. DOI: 10.1038/s41594-025-01531-7 From NLM.

(29) Alday, P. H.; Bruzual, I.; Nilsen, A.; Pou, S.; Winter, R.; Ben Mamoun, C.; Riscoe, M. K.; Doggett, J. S. Genetic Evidence for Cytochrome b Qi Site Inhibition by 4(1H)-Quinolone-3-Diarylethers and Antimycin in Toxoplasma gondii. Antimicrob Agents Chemother 2017, 61 (2). DOI: 10.1128/aac.01866-16 From NLM.

(30) Kümpornsin, K.; Kochakarn, T.; Yeo, T.; Okombo, J.; Luth, M. R.; Hoshizaki, J.; Rawat, M.; Pearson, R. D.; Schindler, K. A.; Mok, S.; Park, H.; Uhlemann, A. C.; Jana, G. P.; Maity, B. C.; Laleu, B.; Chenu, E.; Duffy, J.; Moliner Cubel, S.; Franco, V.; Gomez-Lorenzo, M. G.; Gamo, F. J.; Winzeler, E. A.; Fidock, D. A.; Chookajorn, T.; Lee, M. C. S. Generation of a mutator parasite to drive resistome discovery in Plasmodium falciparum. Nat Commun 2023, 14 (1), 3059. DOI: 10.1038/s41467-023-38774-1 From NLM.

(31) *Molecular Operating Environment (MOE)*, *2022.02*; 1010 Sherbooke St. West, Suite #910, Montreal, QC, Canada, 2023. (accessed.

(32) Verdonk, M. L.; Cole, J. C.; Hartshorn, M. J.; Murray, C. W.; Taylor, R. D. Improved protein-ligand docking using GOLD. Proteins 2003, 52 (4), 609–623. DOI: 10.1002/prot.10465 From NLM.

(33) Wang, J.; Wolf, R. M.; Caldwell, J. W.; Kollman, P. A.; Case, D. A. Development and testing of a general amber force field. J Comput Chem 2004, 25 (9), 1157–1174. DOI: 10.1002/jcc.20035 From NLM.

(34) Song, Z.; Iorga, B. I.; Mounkoro, P.; Fisher, N.; Meunier, B. The antimalarial compound ELQ-400 is an unusual inhibitor of the bc(1) complex, targeting both Q(o) and Q(i) sites. FEBS Lett 2018, 592 (8), 1346–1356. DOI: 10.1002/1873-3468.13035 From NLM.

(35) Kelly, J. X.; Winter, R. W.; Braun, T. P.; Osei-Agyemang, M.; Hinrichs, D. J.; Riscoe, M. K. Selective killing of the human malaria parasite Plasmodium falciparum by a benzylthiazolium dye. Exp Parasitol 2007, 116 (2), 103–110. DOI: 10.1016/j.exppara.2006.12.001 From NLM.

(36) Kelly, J. X.; Smilkstein, M. J.; Brun, R.; Wittlin, S.; Cooper, R. A.; Lane, K. D.; Janowsky, A.; Johnson, R. A.; Dodean, R. A.; Winter, R.; Hinrichs, D. J.; Riscoe, M. K. Discovery of dual function acridones as a new antimalarial chemotype. Nature 2009, 459 (7244), 270–273. DOI: 10.1038/nature07937 From NLM.

(37) Stickles, A. M.; Ting, L. M.; Morrisey, J. M.; Li, Y.; Mather, M. W.; Meermeier, E.; Pershing, A. M.; Forquer, I. P.; Miley, G. P.; Pou, S.; Winter, R. W.; Hinrichs, D. J.; Kelly, J. X.; Kim, K.; Vaidya, A. B.; Riscoe, M. K.; Nilsen, A. Inhibition of cytochrome bc1 as a strategy for single-dose, multi-stage antimalarial therapy. Am J Trop Med Hyg 2015, 92 (6), 1195–1201. DOI: 10.4269/ajtmh.14-0553 From NLM.

(38) Stickles, A. M.; Smilkstein, M. J.; Morrisey, J. M.; Li, Y.; Forquer, I. P.; Kelly, J. X.; Pou, S.; Winter, R. W.; Nilsen, A.; Vaidya, A. B.; Riscoe, M. K. Atovaquone and ELQ-300 Combination Therapy as a Novel Dual-Site Cytochrome bc1 Inhibition Strategy for Malaria. Antimicrob Agents Chemother 2016, 60 (8), 4853–4859. DOI: 10.1128/aac.00791-16 From NLM.

(39) Srivastava, I. K.; Vaidya, A. B. A mechanism for the synergistic antimalarial action of atovaquone and proguanil. Antimicrob Agents Chemother 1999, 43 (6), 1334–1339. DOI: 10.1128/aac.43.6.1334 From NLM.

(40) Srivastava, I. K.; Morrisey, J. M.; Darrouzet, E.; Daldal, F.; Vaidya, A. B. Resistance mutations reveal the atovaquone-binding domain of cytochrome b in malaria parasites. Mol Microbiol 1999, 33 (4), 704–711. DOI: 10.1046/j.1365-2958.1999.01515.x From NLM.

(41) Skinner-Adams, T. S.; Fisher, G. M.; Riches, A. G.; Hutt, O. E.; Jarvis, K. E.; Wilson, T.; von Itzstein, M.; Chopra, P.; Antonova-Koch, Y.; Meister, S.; Winzeler, E. A.; Clarke, M.; Fidock, D. A.; Burrows, J. N.; Ryan, J. H.; Andrews, K. T. Cyclization-blocked proguanil as a strategy to improve the antimalarial activity of atovaquone. Commun Biol 2019, 2, 166. DOI: 10.1038/s42003-019-0397-3 From NLM.

(42) van Schalkwyk, D. A.; Riscoe, M. K.; Pou, S.; Winter, R. W.; Nilsen, A.; Duffey, M.; Moon, R. W.; Sutherland, C. J. Novel Endochin-Like Quinolones Exhibit Potent In Vitro Activity against Plasmodium knowlesi but Do Not Synergize with Proguanil. Antimicrob Agents Chemother 2020, 64 (5). DOI: 10.1128/aac.02549-19 From NLM.

(43) Bennett, T. N.; Paguio, M.; Gligorijevic, B.; Seudieu, C.; Kosar, A. D.; Davidson, E.; Roepe, P. D. Novel, rapid, and inexpensive cell-based quantification of antimalarial drug efficacy. Antimicrob Agents Chemother 2004, 48 (5), 1807–1810. DOI: 10.1128/aac.48.5.1807-1810.2004 From NLM.

(44) Smilkstein, M.; Sriwilaijaroen, N.; Kelly, J. X.; Wilairat, P.; Riscoe, M. Simple and inexpensive fluorescence-based technique for high-throughput antimalarial drug screening. Antimicrob Agents Chemother 2004, 48 (5), 1803–1806. DOI: 10.1128/aac.48.5.1803-1806.2004 From NLM.

(45) Liao, P. C.; Bergamini, C.; Fato, R.; Pon, L. A.; Pallotti, F. Isolation of mitochondria from cells and tissues. Methods Cell Biol 2020, 155, 3–31. DOI: 10.1016/bs.mcb.2019.10.002 From NLM.

(46) Pou, S.; Liebman, K. M.; Winter, R. W.; Nilsen, A.; Li, Y.; Lyche, I. N.; Riscoe, T. M.; Montgomery, J.; Gramelspacher, M. J.; Dodean, R. A.; Zakharov, L. N.; Nepal, B.; Kelly, J. X.; Smilkstein, M. J.; Kortagere, S.; Vaidya, A. B.; Alday, P. H.; Doggett, J. S.; Kudyba, K.; Roncal, N.; Ashraf, K.; Leed, S.; Lee, P. J.; Madejczyk, M. S.; Roth, A.; Riscoe, M. K. Revisiting 2-Substituted-4(1H)-Quinolones for Targeting the Plasmodium falciparum Cytochrome bc(1) Complex. J Med Chem 2026, 69 (12), 14114–14139. DOI: 10.1021/acs.jmedchem.5c03295 From NLM.

(47) Liu, W. Y.; Hsieh, Y. S.; Ko, H. H.; Wu, Y. T. Formulation Approaches to Crystalline Status Modification for Carotenoids: Impacts on Dissolution, Stability, Bioavailability, and Bioactivities. Pharmaceutics 2023, 15 (2). DOI: 10.3390/pharmaceutics15020485 From NLM.

(48) Peters, W. The chemotherapy of rodent malaria, XXII. The value of drug-resistant strains of P. berghei in screening for blood schizontocidal activity. Ann Trop Med Parasitol 1975, 69 (2), 155–171. From NLM.

(49) Anthony, M. P.; Burrows, J. N.; Duparc, S.; Moehrle, J. J.; Wells, T. N. The global pipeline of new medicines for the control and elimination of malaria. Malar J 2012, 11, 316. DOI: 10.1186/1475-2875-11-316 From NLM.

(50) Mischlinger, J.; Agnandji, S. T.; Ramharter, M. Single dose treatment of malaria - current status and perspectives. Expert Rev Anti Infect Ther 2016, 14 (7), 669–678. DOI: 10.1080/14787210.2016.1192462 From NLM.

(51) Mbassi, D. E.; Pfaffendorf, C.; Mombo-Ngoma, G.; Kreuels, B.; Ramharter, M. Real-life effectiveness of anti-malarial treatment regimens: what are we aiming for? Malar J 2023, 22 (1), 189. DOI: 10.1186/s12936-023-04606-2 From NLM.

(52) Bisht, S., Chauhan, V., Patel P. Clinical Significance of Volume of Distribution in Pharmacotherapy. Statpearls, 2026. https://www.ncbi.nlm.nih.gov/books/NBK545280/(accessed 2025 January).

(53) Gibson, C. R.; Gleason, A.; Messina, E. Measurement of total liver blood flow in intact anesthetized rats using ultrasound imaging. Pharmacol Res Perspect 2021, 9 (2), e00731. DOI: 10.1002/prp2.731 From NLM.

(54) Rescigno, A. Area under the curve and bioavailability. Pharmacol Res 2000, 42 (6), 539–540. DOI: 10.1006/phrs.2000.0719 From NLM.

(55) Rescigno, A. Foundations of pharmacokinetics. Pharmacol Res 2000, 42 (6), 527–538. DOI: 10.1006/phrs.2000.0718.

(56) Goodman, C. D.; Siregar, J. E.; Mollard, V.; Vega-Rodríguez, J.; Syafruddin, D.; Matsuoka, H.; Matsuzaki, M.; Toyama, T.; Sturm, A.; Cozijnsen, A.; Jacobs-Lorena, M.; Kita, K.; Marzuki, S.; McFadden, G. I. Parasites resistant to the antimalarial atovaquone fail to transmit by mosquitoes. Science 2016, 352 (6283), 349–353. DOI: 10.1126/science.aad9279 From NLM.

(57) Balta, V. A.; Stiffler, D.; Sayeed, A.; Tripathi, A. K.; Elahi, R.; Mlambo, G.; Bakshi, R. P.; Dziedzic, A. G.; Jedlicka, A. E.; Nenortas, E.; Romero-Rodriguez, K.; Canonizado, M. A.; Mann, A.; Owen, A.; Sullivan, D. J.; Prigge, S. T.; Sinnis, P.; Shapiro, T. A. Clinically relevant atovaquone-resistant human malaria parasites fail to transmit by mosquito. Nat Commun 2023, 14 (1), 6415. DOI: 10.1038/s41467-023-42030-x From NLM.

(58) Potharaju, S.; Mutyam, S. K.; Liu, M.; Green, C.; Frueh, L.; Nilsen, A.; Pou, S.; Winter, R.; Riscoe, M. K.; Shankar, G. Improving solubility and oral bioavailability of a novel antimalarial prodrug: comparing spray-dried dispersions with self-emulsifying drug delivery systems. Pharm Dev Technol 2020, 25 (5), 625–639. DOI: 10.1080/10837450.2020.1725893 From NLM.

(59) Macedo, L. O.; Masiero, J. F.; Bou-Chacra, N. A. Drug Nanocrystals in Oral Absorption: Factors That Influence Pharmacokinetics. Pharmaceutics 2024, 16 (9). DOI: 10.3390/pharmaceutics16091141 From NLM.

(60) Macintyre, F.; Ramachandruni, H.; Burrows, J. N.; Holm, R.; Thomas, A.; Möhrle, J. J.; Duparc, S.; Hooft van Huijsduijnen, R.; Greenwood, B.; Gutteridge, W. E.; Wells, T. N. C.; Kaszubska, W. Injectable anti-malarials revisited: discovery and development of new agents to protect against malaria. Malar J 2018, 17 (1), 402. DOI: 10.1186/s12936-018-2549-1 From NLM.

(61) Chiu, J. E.; Renard, I.; Pal, A. C.; Singh, P.; Vydyam, P.; Thekkiniath, J.; Kumar, M.; Gihaz, S.; Pou, S.; Winter, R. W.; Dodean, R.; Frueh, L.; Nilsen, A. C.; Riscoe, M. K.; Doggett, J. S.; Mamoun, C. B. Effective Therapy Targeting Cytochrome bc(1) Prevents Babesia Erythrocytic Development and Protects from Lethal Infection. Antimicrob Agents Chemother 2021, 65 (9), e0066221. DOI: 10.1128/aac.00662-21 From NLM.

(62) Silva, M. G.; Bastos, R. G.; Stone Doggett, J.; Riscoe, M. K.; Pou, S.; Winter, R.; Dodean, R. A.; Nilsen, A.; Suarez, C. E. Endochin-like quinolone-300 and ELQ-316 inhibit Babesia bovis, B. bigemina, B. caballi and Theileria equi. Parasit Vectors 2020, 13 (1), 606. DOI: 10.1186/s13071-020-04487-3 From NLM.

(63) Doggett, J. S.; Schultz, T.; Miller, A. J.; Bruzual, I.; Pou, S.; Winter, R.; Dodean, R.; Zakharov, L. N.; Nilsen, A.; Riscoe, M. K.; Carruthers, V. B. Orally Bioavailable Endochin-Like Quinolone Carbonate Ester Prodrug Reduces Toxoplasma gondii Brain Cysts. Antimicrob Agents Chemother 2020, 64 (9). DOI: 10.1128/aac.00535-20 From NLM.

(64) Eberhard, N.; Balmer, V.; Müller, J.; Müller, N.; Winter, R.; Pou, S.; Nilsen, A.; Riscoe, M.; Francisco, S.; Leitao, A.; Doggett, J. S.; Hemphill, A. Activities of Endochin-Like Quinolones Against in vitro Cultured Besnoitia besnoiti Tachyzoites. Front Vet Sci 2020, 7, 96. DOI: 10.3389/fvets.2020.00096 From NLM.

(65) Ortiz, D.; Forquer, I.; Boitz, J.; Soysa, R.; Elya, C.; Fulwiler, A.; Nilsen, A.; Polley, T.; Riscoe, M. K.; Ullman, B.; Landfear, S. M. Targeting the Cytochrome bc1 Complex of Leishmania Parasites for Discovery of Novel Drugs. Antimicrob Agents Chemother 2016, 60 (8), 4972–4982. DOI: 10.1128/aac.00850-16 From NLM.

(66) Lawres, L. A.; Garg, A.; Kumar, V.; Bruzual, I.; Forquer, I. P.; Renard, I.; Virji, A. Z.; Boulard, P.; Rodriguez, E. X.; Allen, A. J.; Pou, S.; Wegmann, K. W.; Winter, R. W.; Nilsen, A.; Mao, J.; Preston, D. A.; Belperron, A. A.; Bockenstedt, L. K.; Hinrichs, D. J.; Riscoe, M. K.; Doggett, J. S.; Ben Mamoun, C. Radical cure of experimental babesiosis in immunodeficient mice using a combination of an endochin-like quinolone and atovaquone. J Exp Med 2016, 213 (7), 1307–1318. DOI: 10.1084/jem.20151519 From NLM.

(67) Anghel, N.; Balmer, V.; Müller, J.; Winzer, P.; Aguado-Martinez, A.; Roozbehani, M.; Pou, S.; Nilsen, A.; Riscoe, M.; Doggett, J. S.; Hemphill, A. Endochin-Like Quinolones Exhibit Promising Efficacy Against Neospora Caninum in vitro and in Experimentally Infected Pregnant Mice. Front Vet Sci 2018, 5, 285. DOI: 10.3389/fvets.2018.00285 From NLM.

(68) Anghel, N.; Imhof, D.; Winzer, P.; Balmer, V.; Ramseier, J.; Haenggeli, K.; Choi, R.; Hulverson, M. A.; Whitman, G. R.; Arnold, S. L. M.; Ojo, K. K.; Van Voorhis, W. C.; Doggett, J. S.; Ortega-Mora, L. M.; Hemphill, A. Endochin-like quinolones (ELQs) and bumped kinase inhibitors (BKIs): Synergistic and additive effects of combined treatments against Neospora caninum infection in vitro and in vivo. Int J Parasitol Drugs Drug Resist 2021, 17, 92–106. DOI: 10.1016/j.ijpddr.2021.08.007 From NLM.

(69) Bruker/Siemens Area Detector Absorption Correction Program; Bruker AXS: Madison, WI, 1998. (accessed.

(70) Sheldrick, G. M. Crystal structure refinement with SHELXL. Acta Crystallogr C Struct Chem 2015, 71 (Pt 1), 3–8. DOI: 10.1107/s2053229614024218 From NLM.

