## Supplemental Information for "Reduction of Resistance Propensity in a Novel Endochin-like Quinolone"

<u>**Supporting Information**</u> to accompany

### *In silico* docking study of ELQ-300 and ELQ-596 docking to the $Q_o$ and $Q_i$ sites of the *Plasmodium falciparum* cytochrome $bc_1$ complex

The three-dimensional structure of *Plasmodium falciparum* cytochrome $bc_1$ complex containing the cytochrome *b* and Rieske protein subunits was modeled using the crystal structure of *Toxoplasma gondii* cytochrome $bc_1$ (PDB ID: 9I4X) as a template.[1] Homology modeling was performed using the Molecular Operating Environment (MOE) software.[2] The modeled structure was subsequently energy-minimized, and appropriate protonation states for ionizable residues were assigned at physiological pH (7.0). Protein–ligand docking was performed using the genetic algorithm-based approach implemented in GOLD (Cambridge Crystallographic Data Centre).[3] Docking calculations for ELQ-300 and ELQ-596 were carried out at both the $Q_o$ and $Q_i$ binding sites. For each site, 30 ligand conformations were generated to adequately sample the conformational space. The resulting protein–ligand complexes were evaluated using the default GOLD scoring function. Prior to docking, all ligands were energy-minimized using the AMBER ff10 force field implemented in MOE.[4]

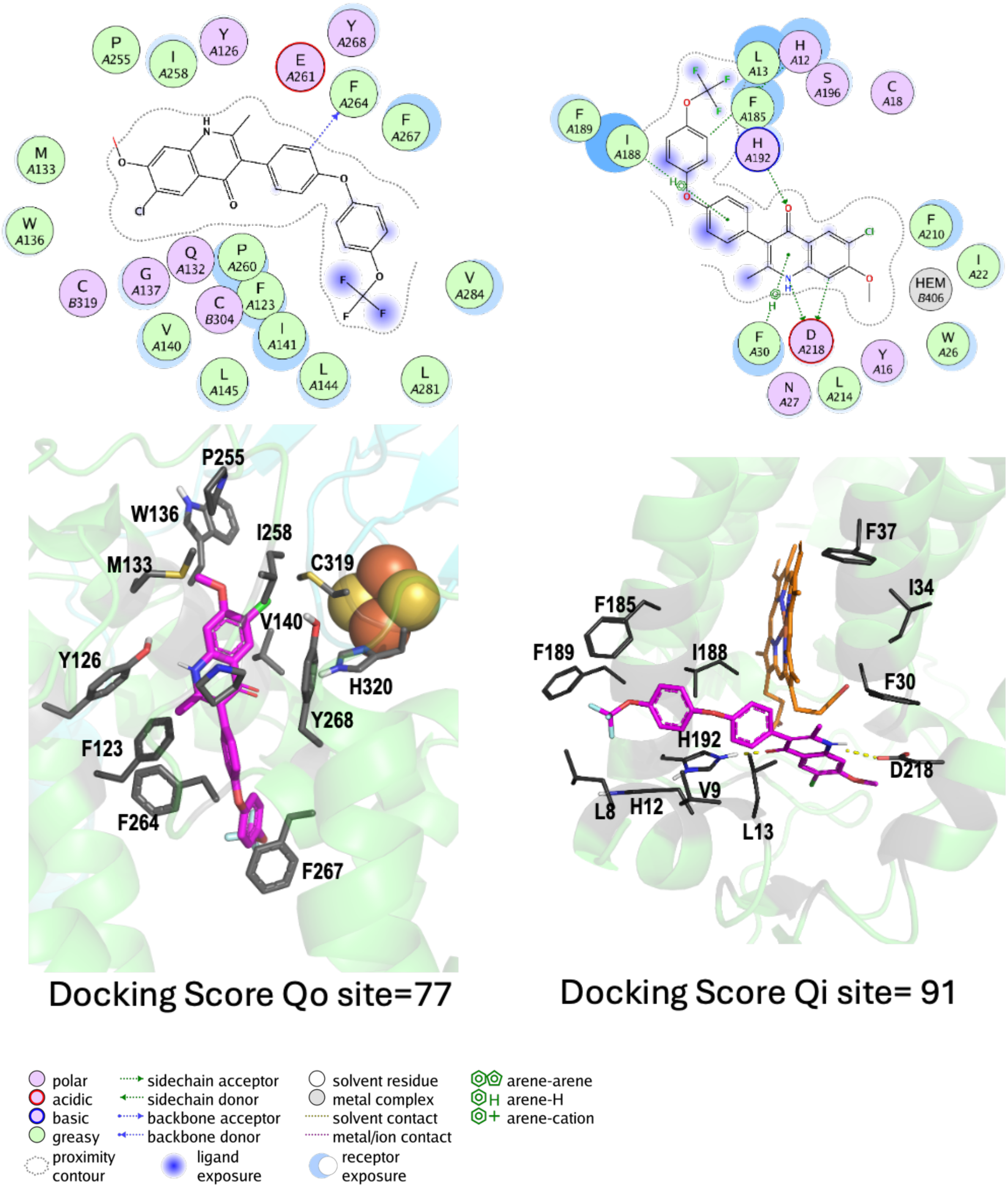


**Figure S1:** Docked complex of ELQ-300 at the $Q_o$ (left) and $Q_i$ (right) sites of the *P. falciparum* cytochrome *b* subunit of the cytochrome $bc_1$ complex.

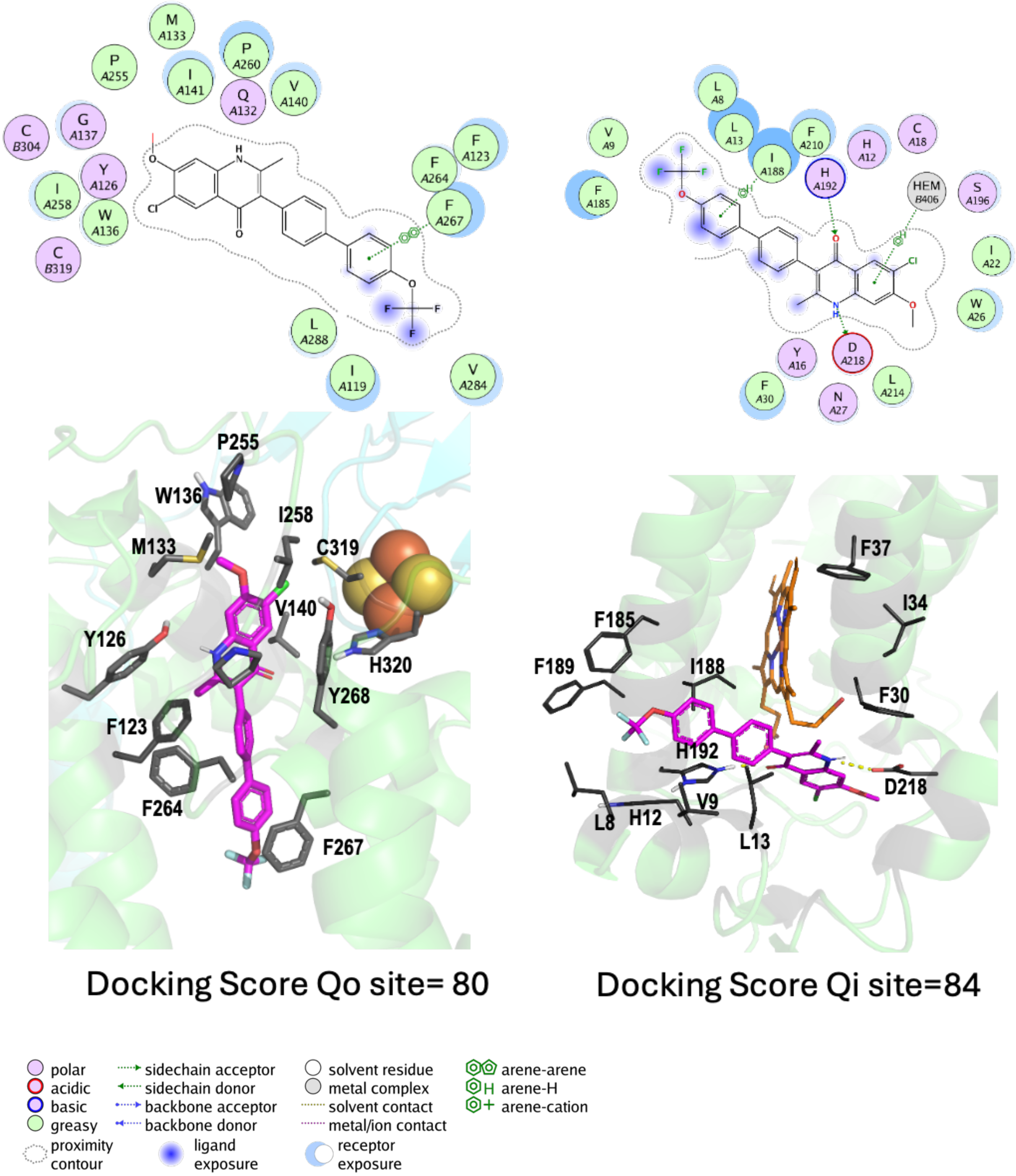


**Figure S2:** Docked complex of ELQ-596 at the $Q_o$ (left) and $Q_i$ (right) sites of the *P. falciparum* cytochrome *b* subunit of the cytochrome $bc_1$ complex.

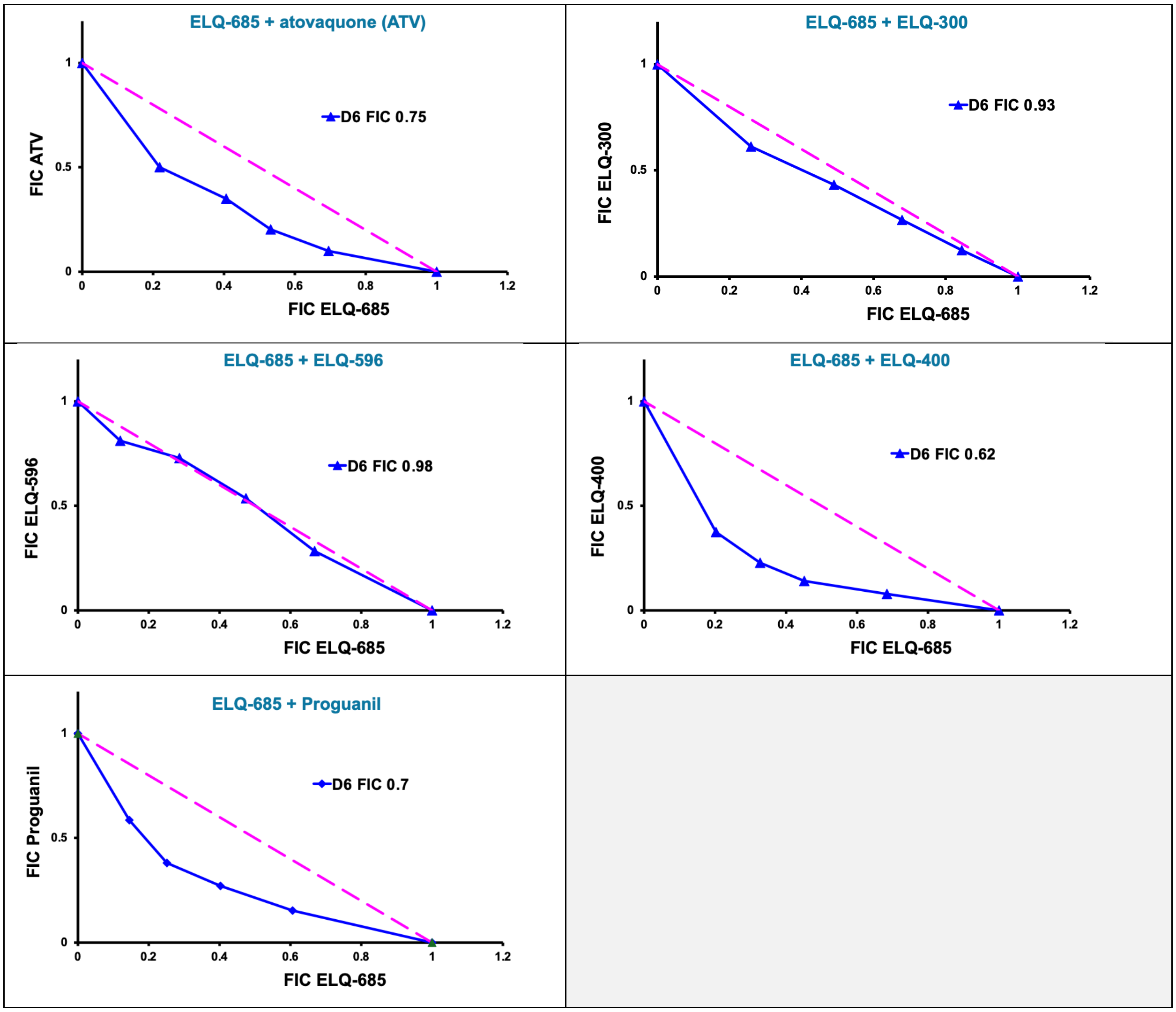


**Figure S3:** Fixed ratio isobolograms for combinations of ELQ-685 with atovaquone (ATV), ELQ-300, ELQ-596, ELQ-400, and proguanil, tested against *P. falciparum* strain D6

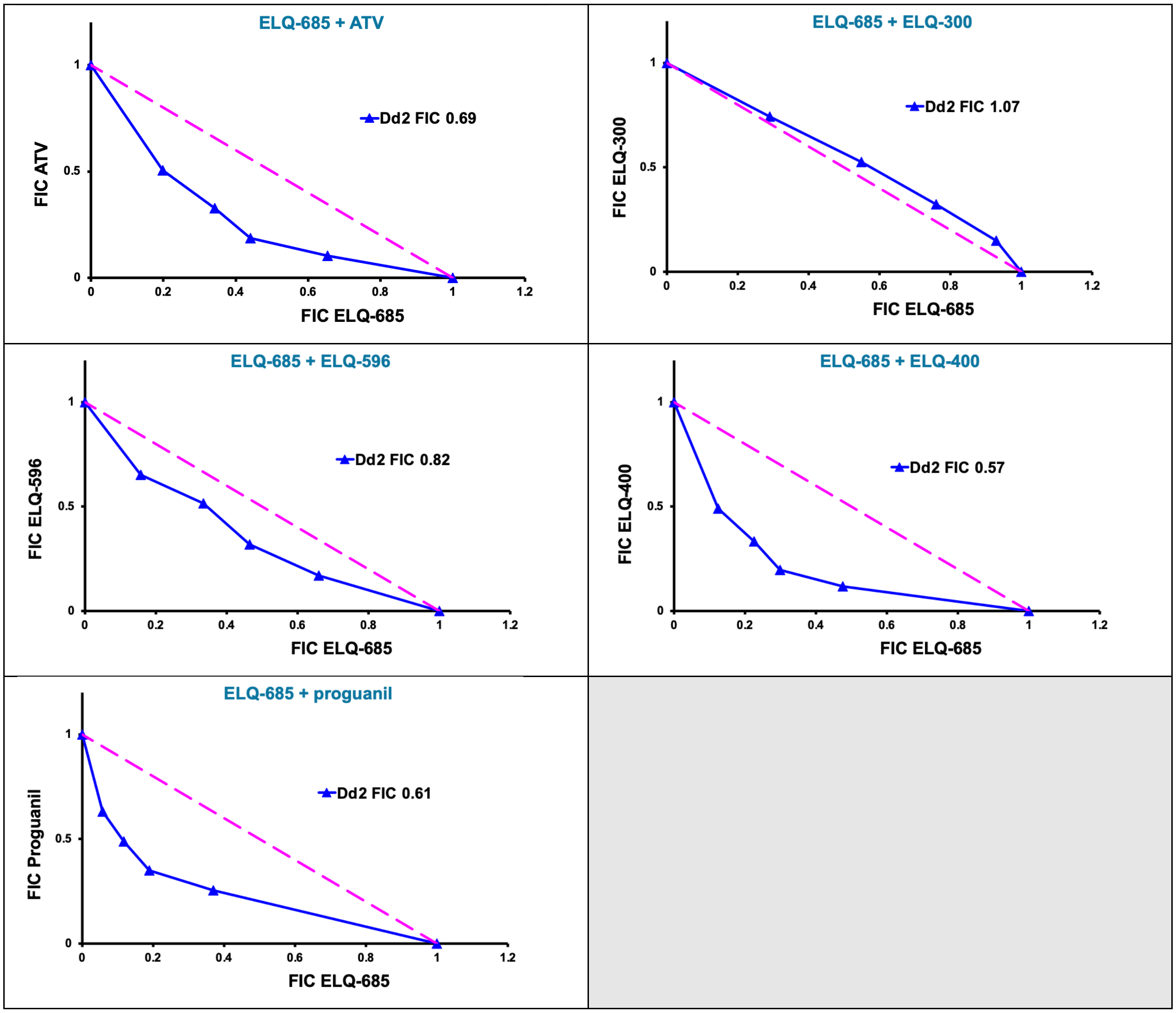


**Figure S4:** Fixed ratio isobolograms for combinations of ELQ-685 with atovaquone (ATV), ELQ-ELQ-300, ELQ-596, ELQ-400, and proguanil, tested against *P. falciparum* strain Dd2

### References


(1) MacLean, A. E.; Shikha, S.; Ferreira Silva, M.; Gramelspacher, M. J.; Nilsen, A.; Liebman, K. M.; Pou, S.; Winter, R. W.; Meir, A.; Riscoe, M. K.; et al. Structure, assembly and inhibition of the Toxoplasma gondii respiratory chain supercomplex. *Nat Struct Mol Biol* **2025**, *32* (8), 1424–1433. DOI: 10.1038/s41594-025-01531-7 From NLM.

(2) *Molecular Operating Environment (MOE), 2022.02*; 1010 Sherbooke St. West, Suite #910, Montreal, QC, Canada, 2023. (accessed.

(3) Verdonk, M. L.; Cole, J. C.; Hartshorn, M. J.; Murray, C. W.; Taylor, R. D. Improved protein-ligand docking using GOLD. *Proteins* **2003**, *52* (4), 609–623. DOI: 10.1002/prot.10465 From NLM.

(4) Wang, J.; Wolf, R. M.; Caldwell, J. W.; Kollman, P. A.; Case, D. A. Development and testing of a general amber force field. *J Comput Chem* **2004**, *25* (9), 1157–1174. DOI: 10.1002/jcc.20035 From NLM.
